# Evolutionary Conservation of Cardiac Regenerative Networks in Zebrafish and Humans: A Computational Systems Biology Investigation of Fisetin and Trans-Resveratrol-Mediated Myocardial Restoration Using Intrinsic Network Pharmacology

**DOI:** 10.64898/2026.12.02.770725

**Authors:** Hemanth Kumar Manikyam, Sunil K. Joshi

## Abstract

Adult human myocardial tissue exhibits limited regenerative capacity following ischemic, oxidative and mechanical injury, frequently resulting in persistent fibrosis, ventricular remodeling and functional impairment. In contrast, zebrafish (Danio rerio) demonstrate substantial cardiac regenerative capacity through coordinated cardiomyocyte proliferation, inflammatory regulation, extracellular matrix remodeling and vascular restoration. The evolutionary conservation of numerous human disease-associated genes in zebrafish provides a biological foundation for investigating conserved but differentially regulated cardiac restoration pathways. The present study investigated the potential molecular complementarity of fisetin and trans-resveratrol in modulating conserved cardiac repair mechanisms, with particular emphasis on ATP6AP2, IFRD1, FOXO3, mitochondrial homeostasis, cellular senescence, inflammatory resolution and myocardial fibrosis. An exploratory computational systems biology framework was developed using Intrinsic Network Pharmacology (INP), incorporating twelve functional myocardial failure and restoration modules constructed from literature-informed molecular targets. Two numerical algorithms were implemented in Python, comprising Monte Carlo-based stochastic simulation of hypothetical log□ gene-expression responses under negative, neutral and positive molecular interaction scenarios, and a five-state nonlinear dynamical model representing oxidative stress, inflammation, fibrosis, viable myocardial tissue and repair-associated activity. Five intervention scenarios were evaluated using 10,000 trajectories per scenario over a simulated 60-day period. Comparative evolutionary genomics and temperature-associated regulatory mechanisms were incorporated as conceptual research frameworks rather than completed genomic analyses. Under the assumed positive-interaction scenario, simulated median gene-expression fold changes of approximately 1.19 were observed for ATP6AP2, IFRD1 and FOXO3, reflecting the assigned probability distributions rather than experimentally established transcriptional responses. Combined fisetin–resveratrol intervention reduced the simulated inflammation and fibrosis indices by approximately 85.3% and 74.94%, respectively, relative to the untreated model, with the median fibrosis index decreasing from 0.438 to 0.110. However, resveratrol alone produced a higher viable myocardial tissue index than the combined intervention, revealing a model-dependent trade-off between inflammatory suppression and repair-associated activity. The hypothetical zebrafish-like benchmark demonstrated substantially greater tissue restoration owing to its assigned regenerative coefficient. These findings highlight potentially important relationships between cellular protection, inflammatory resolution, extracellular matrix remodeling and regenerative signaling, providing a computational foundation for investigating fisetin and trans-resveratrol as candidate modulators of conserved cardiac repair pathways. Nevertheless, pharmacological synergy, compound-specific gene activation and genuine human myocardial regeneration remain experimentally unestablished. Comprehensive comparative genomic analysis, experimental transcriptomics, concentration-dependent pharmacological investigations and functional cardiac validation are required to establish the biological and translational significance of these computational findings.

## 1. Introduction

### 1.1. Biological limitations of adult human cardiac regeneration

Cardiovascular diseases remain a major cause of global morbidity and mortality. Myocardial injury resulting from ischemia, metabolic dysfunction, oxidative stress and pathological haemodynamic loading can initiate complex molecular responses involving mitochondrial impairment, inflammatory activation, cellular death and extracellular matrix remodelling.

Adult mammalian cardiomyocytes possess limited proliferative capacity. Following substantial myocardial injury, damaged tissue is frequently replaced by collagen-rich scar tissue rather than newly generated contractile myocardium.

Although scar formation initially maintains mechanical integrity, persistent fibrosis can impair myocardial compliance, ventricular contraction, electrical conduction and overall cardiac performance.

The limited capacity of the adult human heart to achieve extensive myocardial regeneration is not necessarily attributable to the absence of regenerative genes but may instead arise from complex differences in transcriptional regulation, epigenetic accessibility, cardiomyocyte maturation, and cell-cycle arrest. Additional contributing factors may include alterations in mitochondrial metabolism, oxidative stress, the duration and regulation of inflammatory responses, extracellular matrix composition, cellular ploidy, and genomic integrity. Furthermore, the precise coordination between proliferative signalling and growth-termination mechanisms may play a critical role in determining the regenerative potential of myocardial tissue. Understanding these interconnected molecular, cellular, and regulatory differences between regenerative and non-regenerative species represents an important opportunity for advancing regenerative medicine and identifying potential therapeutic targets capable of promoting controlled myocardial repair and functional restoration in the adult human heart.

### 1.2. Zebrafish as an evolutionary model of human cardiac regeneration

Zebrafish are widely employed in developmental biology, comparative genomics, cardiovascular research and pharmacological discovery because of their genetic tractability and conservation of fundamental vertebrate molecular pathways.

Unlike adult mammals, zebrafish can regenerate substantial portions of injured myocardial tissue. Experimental cardiac injury models have demonstrated that surviving cardiomyocytes can undergo partial dedifferentiation, re-enter the cell cycle and contribute to newly formed myocardium.

This process involves coordinated interactions among cardiomyocytes, epicardial cells, endocardial cells, fibroblasts, immune populations and vascular endothelial cells.

Cardiac regeneration in zebrafish is therefore a multicellular systems-level phenomenon rather than the consequence of a single regenerative gene.

The landmark investigations of Poss and colleagues and subsequent lineage-tracing studies established that pre-existing cardiomyocytes contribute substantially to regenerated zebrafish myocardium [1–3].

### 1.3. Evolutionary genomic conservation between zebrafish and humans

The zebrafish and human lineages share an ancient vertebrate evolutionary ancestry. Despite substantial anatomical, physiological and environmental divergence, many molecular systems involved in development, cellular survival, metabolism and disease remain evolutionarily conserved.

The zebrafish reference genome analysis published by Howe et al. in 2013 identified extensive orthologous relationships between zebrafish and human protein-coding genes [4].

The corresponding data are presented in Table 1.

**Table 1.** Historical comparative genomic evidence.

| **Genomic parameter** | **Reported value** |
|---|---|
| Human protein-coding genes in the historical analysis | 20,479 |
| Zebrafish protein-coding genes | 26,206 |
| Human genes with at least one zebrafish orthologue | 14,623 |
| Proportion of human genes with zebrafish orthologues | 71.4% |
| Zebrafish genes with human orthologues | 18,029 |
| Human disease-associated genes with zebrafish counterparts | Approximately 82% |

These values represent historical published orthology estimates, not newly calculated sequence identity percentages.

Importantly, the observation that approximately 71% of human genes possess zebrafish orthologues does not mean that the two genomes are 71% identical at the nucleotide level.

The corresponding data are presented in Table 2.

**Table 2.**
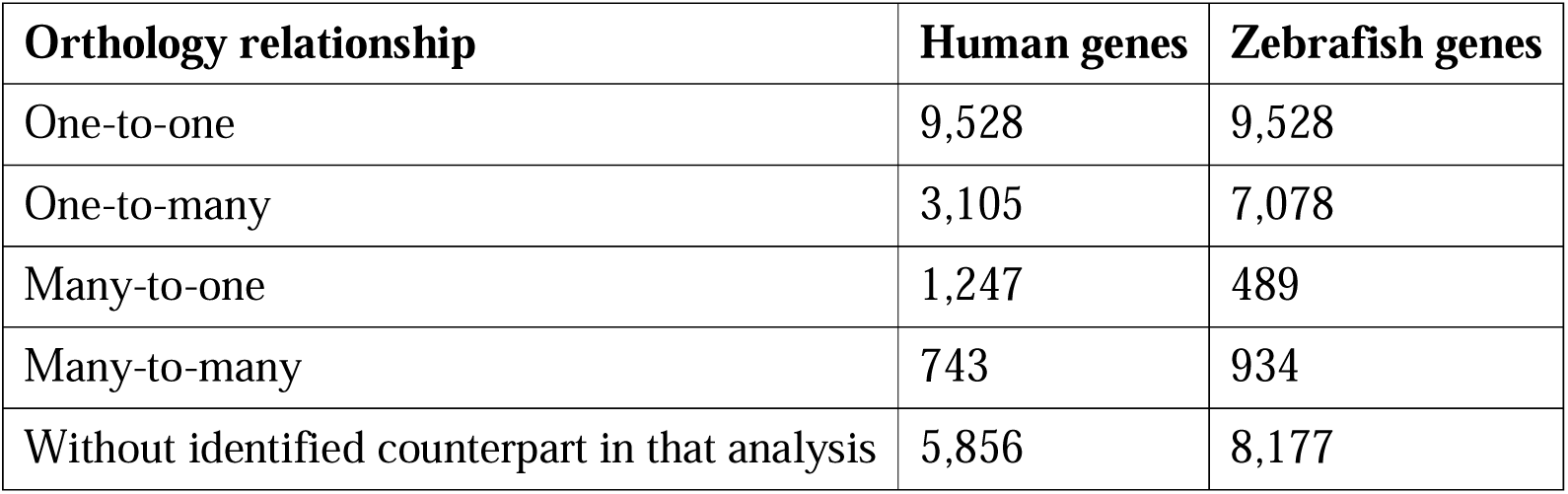
Historical orthology relationship categories.

The presence of one-to-many relationships is particularly important because teleost genome duplication generated additional gene copies that may subsequently undergo functional specialization, regulatory divergence or partial redundancy. (Table 2).

Such evolutionary changes could contribute to differences in tissue repair capacity. However, a direct causal relationship between gene duplication and cardiac regeneration requires experimental demonstration.

### 1.4. Reference genomes selected for comparative investigation

For the proposed comparative genomic extension of Intrinsic Network Pharmacology (INP 8.2.1), the reference genome assemblies of zebrafish (Danio rerio) and humans (Homo sapiens) were selected to establish a computational foundation for investigating evolutionary conservation and differential regulation of cardiac regenerative pathways. The selected reference assemblies were GRCz12tu for zebrafish (NCBI accession: GCF_049306965.1) and GRCh38.p14 for humans (NCBI accession: GCF_000001405.40) [5,6]. The proposed comparative genomic workflow encompasses the acquisition, indexing and systematic analysis of genomic DNA sequences, protein sequences, coding DNA sequences (CDS), RNA annotations and gene-feature files. This framework is intended to facilitate the identification of orthologous and paralogous genes, conserved protein domains, evolutionary regulatory divergence and molecular pathways associated with myocardial injury, cellular repair and cardiac regeneration. Although the reference genome assemblies have been identified, complete sequence acquisition, genome-wide alignment and comparative genomic analysis have not yet been completed. Consequently, the present manuscript does not report newly calculated gene-specific sequence identities, evolutionary distances or protein structural conservation scores. These analyses constitute an essential component of the subsequent computational validation phase, aimed at elucidating the evolutionary molecular determinants underlying the differential cardiac regenerative capacities of zebrafish and humans.

### 1.5. Evolutionary regulatory divergence and cardiac restoration

The central evolutionary hypothesis of this investigation is that differences in cardiac regenerative capacity may arise partly from the regulation of conserved genes rather than exclusively from species-specific genetic content. (Figure 1).

**Figure 1.**
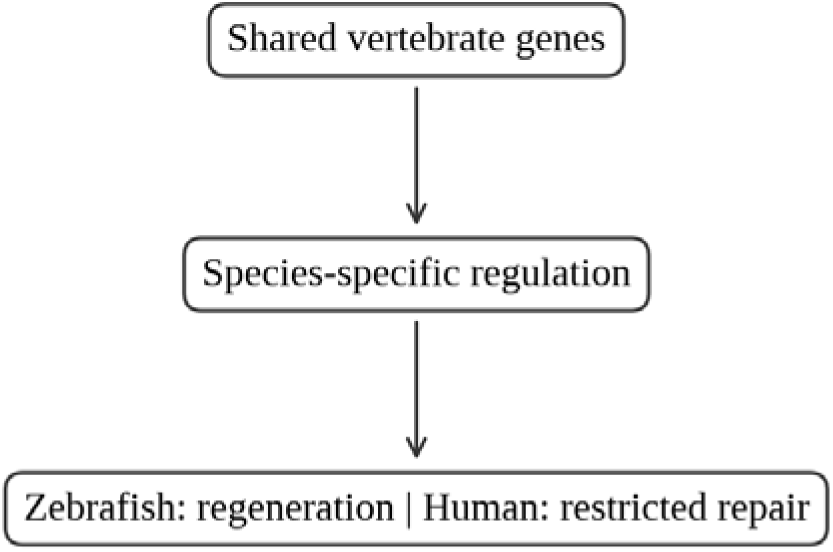
Conceptual evolutionary model of differential cardiac regenerative capacity. (Reconstructed from manuscript text or numerical data; original graphic unavailable.)

Figure 1 presents conceptual evolutionary model of differential cardiac regenerative capacity.

Three genes were prioritized for the initial computational expression investigation: ATP6AP2, IFRD1 and FOXO3.

#### 1.5.1. ATP6AP2

ATP6AP2 encodes a multifunctional protein commonly referred to as the (pro)renin receptor. It is associated with vacuolar ATPase function, lysosomal acidification, intracellular homeostasis and Wnt-related signalling.

Its role in lysosomal and autophagic regulation makes it a candidate for investigating the removal of damaged cellular components following myocardial injury.

However, ATP6AP2 also participates in cardiovascular and pathological signalling processes. Indiscriminate overexpression cannot be assumed to produce beneficial regeneration.

#### 1.5.2. IFRD1

Interferon-related developmental regulator 1 is involved in transcriptional regulation, cellular differentiation and injury-associated responses.

Its identification in comparative cardiac regeneration expression studies supports investigation of its potential role in the transition between injury recognition, cellular plasticity and tissue restoration.

Direct regulation of IFRD1 by fisetin or trans-resveratrol remains unverified.

#### 1.5.3. FOXO3

FOXO3 belongs to the forkhead box O family of transcription factors and participates in oxidative stress responses, autophagy, cellular metabolism, apoptosis and cell-cycle regulation.

FOXO3 activity is influenced by phosphorylation, acetylation, nuclear localization and upstream regulatory pathways.

Consequently, changes in FOXO3 messenger RNA abundance alone are insufficient to establish activation of its downstream transcriptional programme.

### 1.6. Temperature, oxygen metabolism and evolutionary cardiac regeneration

Zebrafish are ectothermic vertebrates commonly maintained at approximately 28°C under laboratory conditions, whereas humans maintain a core body temperature near 37°C.

These physiological differences provide a rationale for investigating the relationships between temperature, mitochondrial metabolism, oxidative stress and regenerative capacity.

However, temperature is only one of several evolutionary variables.

Postnatal mammalian cardiac maturation involves substantial metabolic changes, including increased mitochondrial oxidative metabolism. Experimental research has associated oxygen-dependent DNA damage responses with postnatal cardiomyocyte cell-cycle arrest [7].

The regenerative capacity of neonatal mammalian hearts further demonstrates that endothermy and mammalian body temperature do not independently prevent myocardial regeneration [8].

The present study therefore proposes a temperature–metabolism–regeneration hypothesis without asserting that reducing human body temperature would restore cardiac regenerative capacity.

### 1.7. Fisetin as a candidate cardiac repair modulator

Chemical formula: C□□ H□□ O□

Molecular weight: 286.24 g/mol

PubChem CID: 5281614

Chemical class: Flavonol

Fisetin is a naturally occurring flavonol investigated for antioxidant, anti-inflammatory and senotherapeutic properties.

Preclinical studies have reported effects on oxidative injury, cellular senescence and survival-associated signalling. Its potential senolytic activity is dependent on cell type, concentration and experimental conditions [9].

The principal pathways selected for the present research include NFE2L2–KEAP1, NF-κB, CDKN2A, CDKN1A and TGF-β–SMAD signalling.

These pathways are relevant to myocardial injury because persistent cellular senescence and excessive inflammatory signalling may contribute to maladaptive tissue remodelling.

### 1.8. Trans-resveratrol as a metabolic regulatory candidate

Trans-resveratrol

Chemical formula: C□□ H□□ O□

Molecular weight: 228.24 g/mol

PubChem CID: 445154

Chemical class: Stilbenoid

Trans-resveratrol has been investigated extensively for its effects on metabolic regulation, mitochondrial function, inflammatory signalling and cellular stress resistance.

Its reported molecular effects involve context-dependent modulation of SIRT1-associated signalling, AMPK, FOXO transcription factors and PGC-1α-related mitochondrial regulation.

Resveratrol has limited systemic exposure to unchanged parent compound following oral administration because of extensive metabolism [10].

This pharmacokinetic limitation is particularly relevant when translating experimental concentrations into human therapeutic hypotheses.

### 1.9. Rationale for combined molecular investigation

The combination of fisetin and trans-resveratrol was selected because their reported molecular activities potentially overlap and complement one another.

Fisetin may influence senescence-associated and inflammatory pathways, whereas resveratrol may influence metabolic adaptation and mitochondrial stress responses.

Nevertheless, complementary mechanisms do not establish pharmacological synergy. Their combination could produce additive, synergistic, antagonistic or concentration-dependent effects.

The present computational investigation was designed to explore these possibilities without assuming that combined administration necessarily produces superior biological restoration.

## 2. Materials and methods

### 2.1. Study design and computational architecture

The present investigation was designed as an exploratory, multiscale computational systems biology study utilizing the Intrinsic Network Pharmacology (INP) framework to investigate the evolutionary conservation of cardiac regenerative mechanisms and the potential complementary molecular activities of fisetin and trans-resveratrol in myocardial protection and restoration. The computational research integrated five principal components: literature-informed comparative evolutionary genomics, construction of human myocardial injury-associated molecular failure and restoration networks, stochastic gene-expression interaction simulation, nonlinear mathematical modelling of myocardial injury and restoration dynamics, and the development of comparative regenerative hypotheses supported by a proposed experimental validation framework. The computational architecture was designed to investigate interconnected molecular and cellular processes, including oxidative stress, mitochondrial dysfunction, inflammatory signalling, cellular senescence, extracellular matrix remodelling, myocardial tissue viability and regenerative activity. Two complementary numerical algorithms, comprising Monte Carlo-based stochastic gene-expression simulation and coupled nonlinear ordinary differential equation modelling, were implemented within the INP computational framework to evaluate individual and combined molecular intervention scenarios. The resulting computational profiles were compared with a hypothetical zebrafish-like regenerative benchmark to investigate potential differences between myocardial protection, tissue preservation and intrinsic regenerative capacity. The comparative evolutionary genomic component was informed by published genomic evidence and established biological mechanisms, while comprehensive genome-wide alignment, transcriptomic integration and experimental calibration remain objectives of subsequent validation studies. The overall computational approach was designed to generate mechanistically informed, reproducible and experimentally testable hypotheses rather than establish definitive pharmacological efficacy or clinical therapeutic outcomes.

### 2.2. Computational environment and reproducibility

The numerical algorithms were implemented using Python and the NumPy numerical computing library. JSON was used for structured storage of simulation parameters, assumptions and numerical outputs.

The NumPy pseudorandom number generator was initialized using a fixed seed of 821.

The corresponding data are presented in Table 3.

**Table 3.** Computational implementation.

| **Parameter** | **Gene-expression model** | **Myocardial model** |
|---|---|---|
| Study identifier | CARDIO-004 | CARDIO-005 |
| Programming language | Python | Python |
| Numerical library | NumPy | NumPy |
| Random seed | 821 | 821 |
| Algorithm | Monte Carlo sampling | Stochastic parameter sampling and Euler integration |
| Independent parameter draws | 300,000 | 10,000 shared across scenarios |
| Evaluated scenarios | Three per gene | Five |
| Simulation duration | Not time-dependent | 60 model days |
| Integration step | Not applicable | 0.1 model day |
| Output format | JSON | JSON |

The integrity of the original INP master source was checked using the SHA-256 cryptographic hashing algorithm.

The recorded master checksum was: 5b15a2d1c704695149cf1b98f6242b6ed645185dd68330c912a10dc524daf7b9

The executable simulation scripts incorporated assertions checking the master checksum before and after numerical execution.

### 2.3. Comparative genomic data architecture

The proposed comparative genomic analysis was designed around reference genome assemblies, annotated protein-coding genes, protein sequences and injury-associated transcriptomic datasets [4,5,6].

The corresponding data are presented in Table 4.

**Table 4.** Proposed genomic and molecular resources.

| **Resource** | **Intended application** |
|---|---|
| NCBI RefSeq | Reference genome and gene annotation |
| Ensembl Compara | Orthology and paralogy |
| ZFIN | Zebrafish gene function and phenotype |
| UniProt | Protein sequence and functional annotation |
| Gene Ontology | Biological process classification |
| KEGG | Molecular pathway mapping |
| Reactome | Molecular reaction networks |
| GEO | Gene-expression datasets |
| SRA | Raw transcriptomic sequencing data |
| PubChem | Molecular identity |
| ChEMBL | Experimental compound–target activity |

These resources constitute the intended data architecture. They were not all queried or integrated during the executed simulations.

#### 2.3.1. Proposed orthology analysis

The comparative genomic workflow would involve extraction of human and zebrafish protein sequences, mapping of gene identifiers and identification of one-to-one and one-to-many orthologues.

For each candidate protein pair, sequence identity would be calculated as:

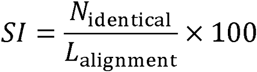

Where:

- *SI* is protein sequence identity.
- *N*_identical_ is the number of identical aligned amino acids.
- *L*_alignment_ is the alignment length.

Sequence coverage, alignment significance, conserved functional domains and gene-tree relationships would additionally be assessed.

Reciprocal sequence similarity searches alone would not be considered sufficient to resolve duplicated teleost genes. Phylogenetic orthology assignments would be incorporated to distinguish true orthologues from paralogues.

#### 2.3.2. Proposed evolutionary regenerative divergence analysis

To compare injury-associated expression responses between regenerative and non-regenerative biological systems, an evolutionary regenerative divergence metric was proposed:

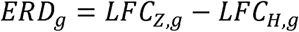

Where:

- *ERD_g_* represents the regenerative expression divergence of gene *g*.
- *LFC_Z,g_* represents zebrafish injury-associated log□ fold change.
- *LFC_H,g_* represents human injury-associated log□ fold change.

Expression changes would be calculated relative to species-specific uninjured controls.

This approach would require harmonization of cell types, injury severity, sampling time and experimental design.

The metric was not calculated in the present study because matched transcriptomic matrices were unavailable.

### 2.4. Construction of the myocardial molecular failure network

A conceptual molecular failure network was constructed by organizing myocardial injury-associated processes into 12 functional modules.

Each module comprised a pathological process, representative molecular regulators and candidate restoration mechanisms.

The corresponding data are presented in Table 5.

**Table 5.**
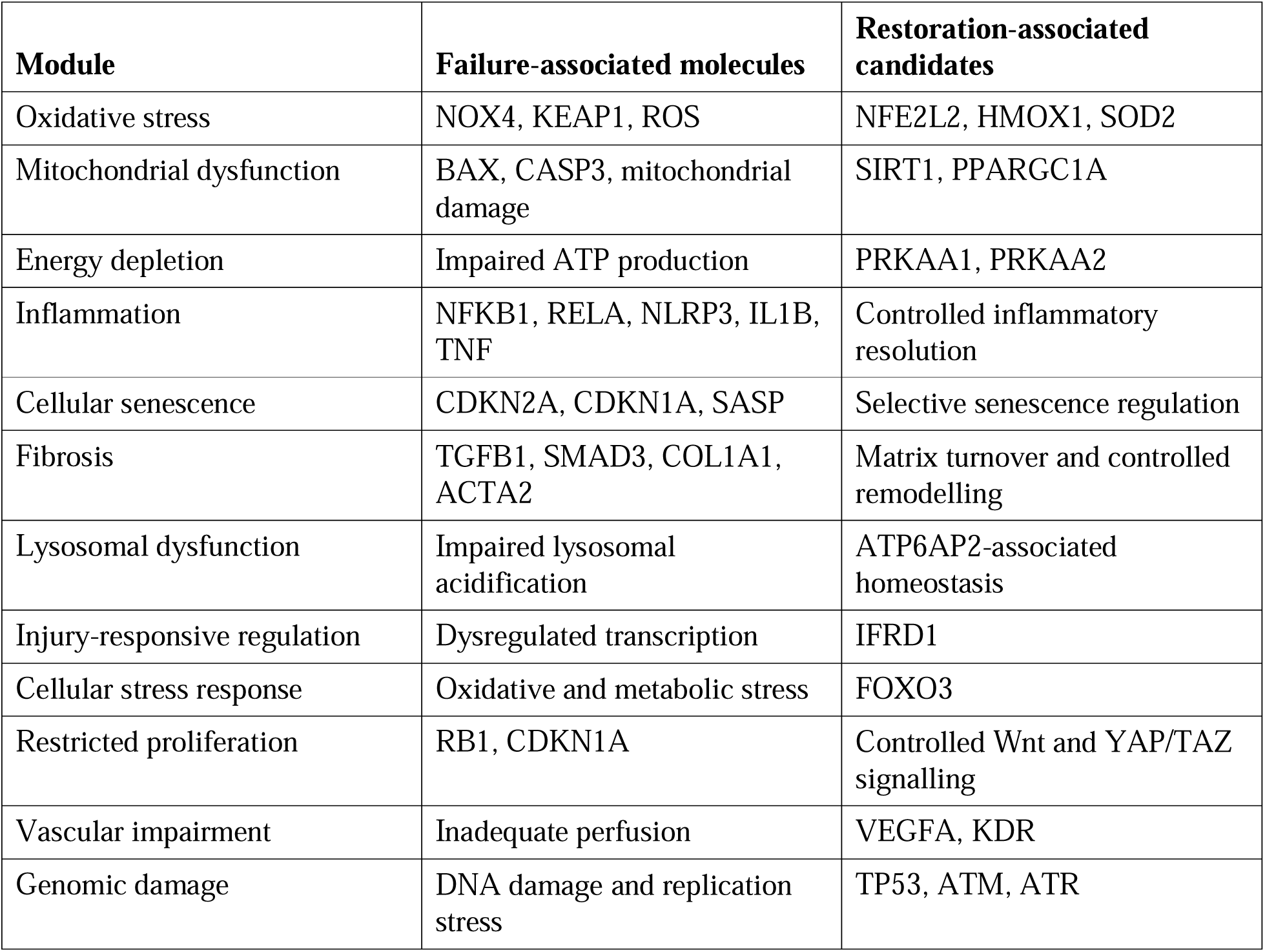
Myocardial failure nodes and molecular restoration targets.

| **Module** | **Failure-associated molecules** | **Restoration-associated candidates** |
|---|---|---|
| Oxidative stress | NOX4, KEAP1, ROS | NFE2L2, HMOX1, SOD2 |
| Mitochondrial dysfunction | BAX, CASP3, mitochondrial damage | SIRT1, PPARGC1A |
| Energy depletion | Impaired ATP production | PRKAA1, PRKAA2 |
| Inflammation | NFKB1, RELA, NLRP3, IL1B, TNF | Controlled inflammatory resolution |
| Cellular senescence | CDKN2A, CDKN1A, SASP | Selective senescence regulation |
| Fibrosis | TGFB1, SMAD3, COL1A1, ACTA2 | Matrix turnover and controlled remodelling |
| Lysosomal dysfunction | Impaired lysosomal acidification | ATP6AP2-associated homeostasis |
| Injury-responsive regulation | Dysregulated transcription | IFRD1 |
| Cellular stress response | Oxidative and metabolic stress | FOXO3 |
| Restricted proliferation | RB1, CDKN1A | Controlled Wnt and YAP/TAZ signalling |
| Vascular impairment | Inadequate perfusion | VEGFA, KDR |
| Genomic damage | DNA damage and replication stress | TP53, ATM, ATR |

The molecular network was manually curated as a conceptual biological representation. No experimentally weighted protein–protein interaction graph or individual gene-level dynamical network was fitted.

### 2.5. Molecular pathway mapping of fisetin and trans-resveratrol

Figure 2 presents literature-informed molecular pathway model of fisetin and trans-resveratrol. The pathway model was organized into two overlapping pharmacological domains:

**Figure 2.**
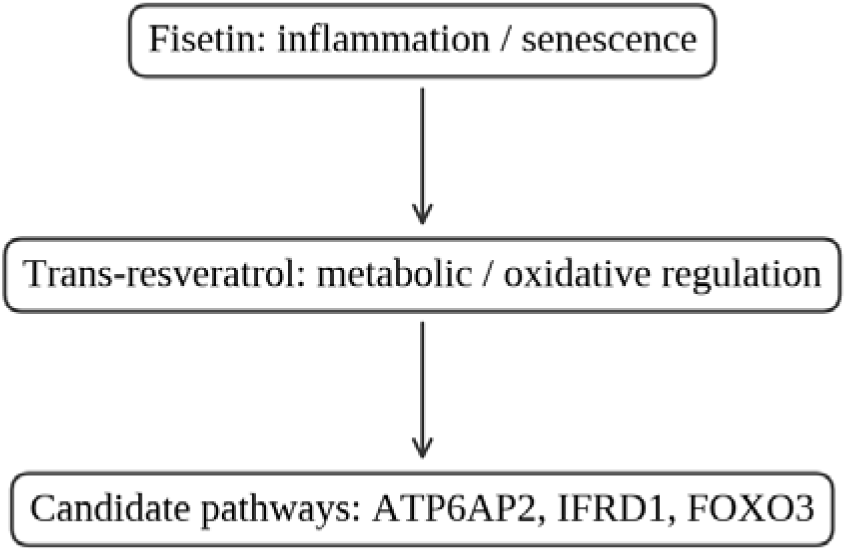
Literature-informed molecular pathway model of fisetin and trans-resveratrol. The arrows do not represent experimentally demonstrated direct binding or combination-specific activation. (Reconstructed from manuscript text or numerical data; original graphic unavailable.)

Fisetin-associated domain: oxidative stress regulation, senescence-associated signalling, inflammatory modulation and extracellular matrix regulation.

Resveratrol-associated domain: metabolic regulation, mitochondrial homeostasis, FOXO-associated transcription and cellular survival.

ATP6AP2 and IFRD1 were incorporated as exploratory evolutionary targets, whereas FOXO3 was included because of its broader mechanistic relationship with metabolic and oxidative stress signalling.

No molecular docking, binding-affinity estimation or target-engagement assay was performed for these compounds.

### 2.6. Algorithm I: Stochastic gene-expression interaction simulation

#### 2.6.1. Model formulation

A Monte Carlo simulation was developed to investigate the consequences of hypothetical fisetin–resveratrol interactions on the expression of ATP6AP2, IFRD1 and FOXO3.

The untreated gene-expression reference was normalized to one.

Individual compound-associated log□ expression changes were represented by random variables:

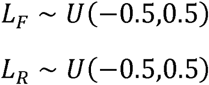

Where *U* denotes a continuous uniform distribution.

The interaction term was defined as:

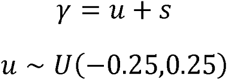

Three hypothetical interaction scenarios, namely negative, neutral and positive interactions, were established to evaluate the potential influence of fisetin and trans-resveratrol on combined gene-expression responses. In the negative interaction scenario, a shift parameter (*s*) of −0.25 was applied, resulting in an interaction range of −0.50 to 0, representing potential antagonistic effects relative to multiplicative independence. In the neutral interaction scenario, the shift parameter was maintained at 0, generating an interaction range of −0.25 to +0.25, representing a balanced distribution of negative and positive interactions without a predetermined directional effect. In the positive interaction scenario, a shift parameter of +0.25 was introduced, producing an interaction range of 0 to +0.50, representing potential synergistic enhancement of the combined gene-expression response relative to multiplicative independence. These three scenarios were designed to systematically investigate the sensitivity of gene-expression outcomes to different molecular interaction assumptions. The assigned shift parameters and interaction ranges were hypothetical computational inputs rather than experimentally determined pharmacological interaction coefficients, thereby enabling an unbiased exploratory assessment without presupposing the biological efficacy or synergistic activity of the investigated compounds.

Combined log□ expression was calculated using:

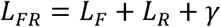

The resulting expression fold change was:

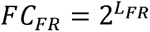

Under strict multiplicative independence, the expected combination fold change would be:

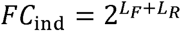

Therefore:

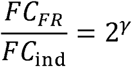

This formulation permits evaluation of deviations from multiplicative independence.

The neutral scenario represents a distribution centred on zero interaction rather than strict independence in every individual draw.

#### 2.6.2. Monte Carlo sampling

For each gene, 100,000 independent sets of random values were generated for the two individual molecular effects and the interaction variable.

The same random draws were reused across the three interaction scenarios for each gene.

A total of 300,000 independent parameter sets and 900,000 scenario-specific expression evaluations were generated.

Identical input distributions were deliberately used for all three genes because experimentally measured gene-specific compound-response distributions were unavailable.

#### 2.6.3. Computational algorithm

The stochastic gene-expression simulation was implemented in Python using the NumPy numerical computing library to evaluate the hypothetical individual and combined effects of fisetin and trans-resveratrol on three selected cardiac regeneration-associated genes, ATP6AP2, IFRD1 and FOXO3.

A fixed pseudorandom seed of 821 was employed to ensure computational reproducibility. For each selected gene, 100,000 independent random values were generated from continuous uniform probability distributions representing the individual molecular effects of fisetin (*f*) and trans-resveratrol (*r*), each ranging from −0.50 to +0.50 on the log□ expression scale. An additional interaction variable (*u*) was sampled from a uniform distribution ranging from −0.25 to +0.25. Three distinct molecular interaction scenarios were subsequently evaluated by introducing shift parameters of −0.25, 0 and +0.25, representing hypothetical negative, neutral and positive interactions, respectively.

The combined gene-expression response was calculated by summing the individual molecular effects and the scenario-adjusted interaction coefficient. The resulting log□ expression values were subsequently transformed into conventional gene-expression fold changes through exponential transformation with base 2. Statistical characterization of the simulated expression distributions was performed using the NumPy quantile function to determine the fifth, fiftieth and ninety-fifth percentiles, representing the lower distribution boundary, median expression response and upper distribution boundary, respectively. Furthermore, the fraction of simulated gene-expression responses exceeding the untreated baseline was calculated by determining the proportion of combined log□ expression values greater than zero. This computational approach enabled systematic assessment of hypothetical molecular interaction effects, expression variability and potential directional changes in gene regulation under predefined simulation conditions.

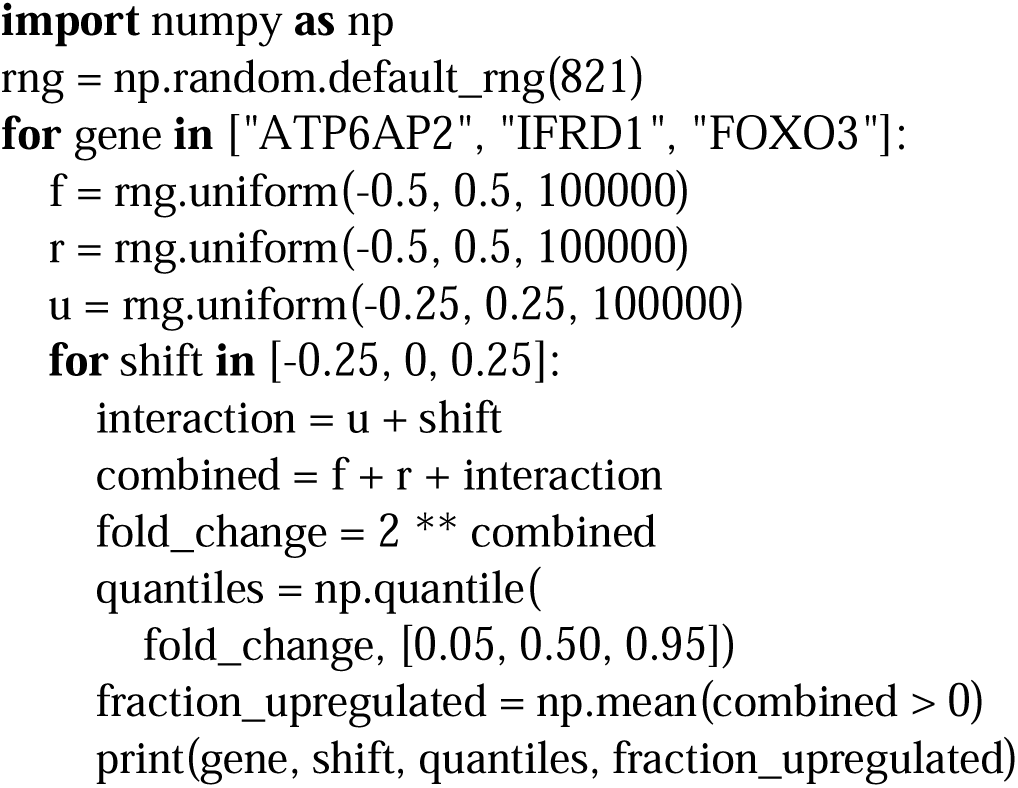

#### 2.6.4. Statistical endpoints

The following numerical endpoints were calculated:

- Median simulated expression fold change.
- Fifth and ninety-fifth percentile expression values.
- Fraction of simulated expression values exceeding the untreated reference.
- Fraction of interaction values exceeding multiplicative independence.

The reported percentile intervals represent the spread of the assumed simulation distributions. They are not confidence intervals derived from biological experiments.

### 2.7. Algorithm II: Nonlinear myocardial injury and restoration model

#### 2.7.1. State variable definition

A five-state dynamical model was constructed to represent interacting myocardial injury and restoration processes.

The state vector was defined as:

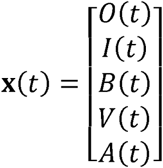

The corresponding data are presented in Table 6.

**Table 6.** Model state variables.

| **Symbol** | **Biological representation** | **Interpretation** |
|---|---|---|
| *O* | Oxidative stress | Higher values indicate greater stress |
| *I* | Inflammation | Higher values indicate greater inflammatory activity |
| *B* | Fibrosis | Higher values indicate greater fibrotic burden |
| *V* | Viable myocardial tissue | Higher values indicate greater tissue viability |
| *A* | Repair-associated activity | Higher values indicate greater repair signalling |

All state variables were dimensionless and bounded between zero and one.

The viable tissue index was not equivalent to ejection fraction, myocardial mass, cardiomyocyte number or a clinically measured viability percentage.

#### 2.7.2. Initial injury state

All intervention groups were assigned identical initial conditions.

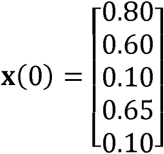

This represented a hypothetical damaged myocardium characterized by substantial oxidative stress and inflammation, early fibrosis, reduced tissue viability and relatively low repair activity.

These initial values were selected for exploratory modelling and were not obtained from patient tissue, imaging or published experimental measurements.

#### 2.7.3. Governing differential equations

The following coupled nonlinear ordinary differential equations were implemented.

Equation 1: Oxidative stress

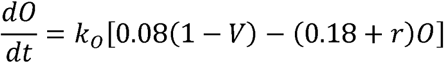

Oxidative stress generation was assumed to increase with loss of viable tissue. Baseline stress clearance was represented by 0.18, with the resveratrol-associated clearance increment represented by *r*.

Equation 2: Inflammation

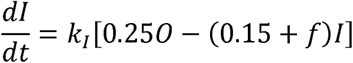

Inflammatory activation was assumed to increase with oxidative stress. Fisetin-associated inflammatory clearance was represented by f.

Equation 3: Fibrosis

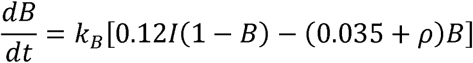

Fibrosis accumulation was assumed to depend on inflammatory activity and the remaining capacity for fibrotic accumulation. Fibrosis resolution was represented by baseline turnover and the regenerative coefficient *ρ*.

Equation 4: Viable myocardial tissue

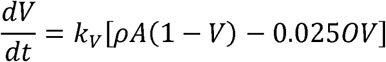

Viable tissue restoration was assumed to depend on repair activity and the regenerative coefficient. Tissue loss was represented by an oxidative stress-dependent term.

Equation 5: Repair-associated activity

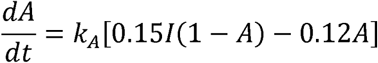

Repair-associated activity was assumed to be stimulated by inflammation and reduced through a baseline termination process.

This final relationship was particularly important because it allowed inflammatory activity to participate in both pathological fibrosis and repair stimulation.

#### 2.7.4. Model parameter definitions

The corresponding data are presented in Table 7.

**Table 7.** Assigned dynamical model coefficients.

| **Parameter** | **Assigned value** | **Mathematical role** |
|---|---|---|
| Oxidative stress generation | 0.08 | Stress associated with tissue loss |
| Baseline oxidative clearance | 0.18 | Stress resolution |
| Oxidative-to-inflammatory coupling | 0.25 | Inflammatory activation |
| Baseline inflammatory clearance | 0.15 | Inflammatory resolution |
| Fibrosis formation | 0.12 | Inflammation-dependent fibrosis |
| Baseline fibrosis clearance | 0.035 | Matrix turnover |
| Oxidative tissue loss | 0.025 | Tissue viability reduction |
| Repair activation | 0.15 | Inflammation-dependent repair |
| Repair termination | 0.12 | Decay of repair activity |
| Human regenerative coefficient | 0.015 | Limited hypothetical restoration |
| Fish-like regenerative coefficient | 0.250 | Enhanced hypothetical restoration |

The numerical coefficients were not experimentally estimated. They were assigned to investigate qualitative dynamical relationships.

The model assumes a simplified association between fisetin and inflammatory clearance and between resveratrol and oxidative stress clearance. It does not explicitly represent their complete molecular pharmacology.

### 2.8. Intervention scenario design

Five numerical scenarios were evaluated.

The corresponding data are presented in Table 8.

**Table 8.**
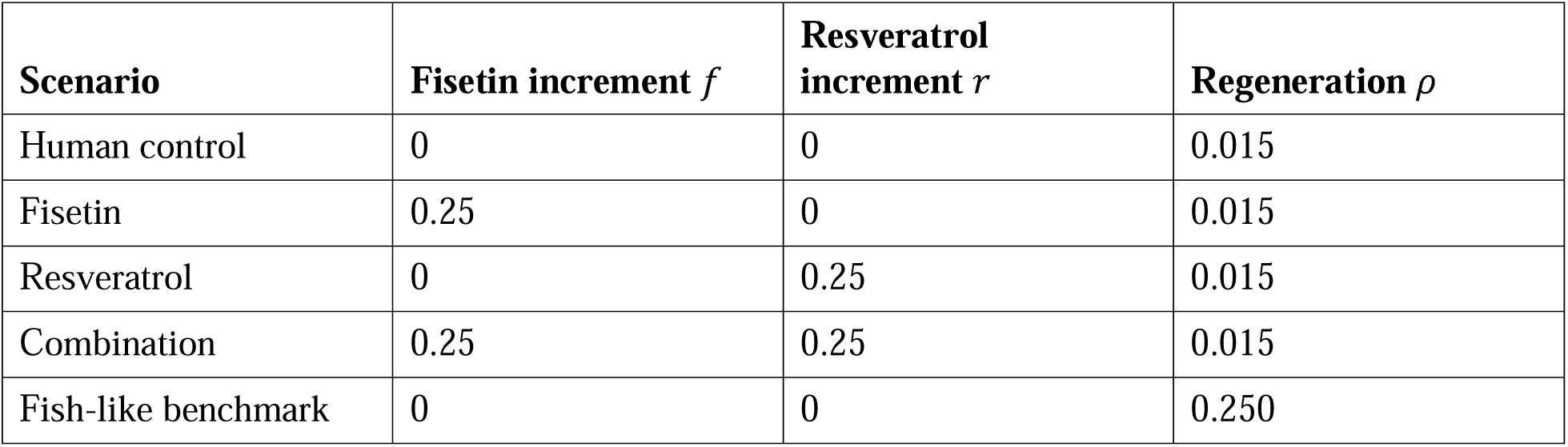
Intervention parameters.

The compound-associated increments were mathematical intervention parameters rather than oral doses, plasma concentrations or experimentally measured rate constants.

The fish-like benchmark was constructed by increasing the regenerative coefficient approximately 16.67-fold relative to the human scenarios.

Consequently, superior tissue restoration in this benchmark was partly predetermined by model construction. It was not an independently predicted biological difference between zebrafish and humans.

### 2.9. Stochastic parameter variability

To examine sensitivity to parameter variation, five independent rate multipliers were sampled for each numerical trajectory:

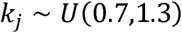

Where *j* represents one of the five state equations.

These multipliers introduced variation of ±30% around the nominal state-specific rates.

A total of 10,000 parameter sets were generated and reused across the five intervention scenarios, yielding 50,000 simulated trajectories.

This shared-parameter design permitted comparisons under matched stochastic assumptions.

The sampled multipliers remained constant within each trajectory. Therefore, the model was a deterministic dynamical system conditional on randomly sampled parameters, rather than a stochastic differential equation driven by time-dependent noise.

### 2.10. Numerical integration algorithm

The coupled equations were integrated using the explicit forward Euler method. For a state vector **x**:

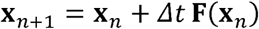

The integration interval was assigned as:

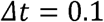

The model was evaluated for 600 integration steps, representing 60 model days.

After each update, state values were constrained to the interval from zero to one using numerical clipping.

The median values were recorded at 10-day intervals.

### Computational implementation

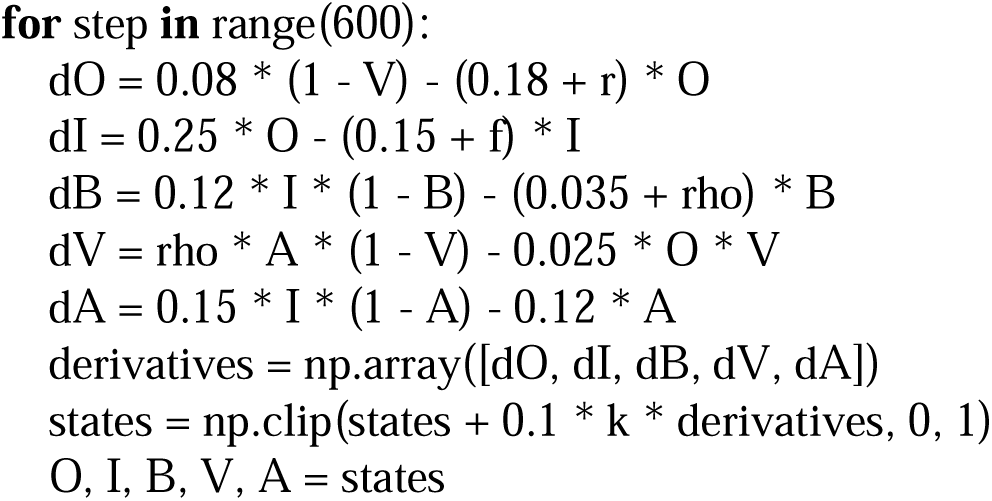

This numerical approach was selected for simplicity, transparency and reproducibility.

Formal numerical convergence testing against smaller integration steps or higher-order solvers was not included in the original simulation.

### 2.11. Proposed pharmacological synergy analysis

A separate experimental synergy framework was developed using Bliss independence. For normalized fractional effects *E_F_* and *E_R_* :

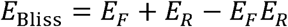

The excess over the expected independent effect would be:

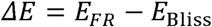

A positive value would indicate an effect exceeding Bliss independence for the specified experimental endpoint.

However, the myocardial dynamical model did not include an explicit fisetin–resveratrol interaction coefficient. Its combined effects emerged from nonlinear coupling between state variables.

Accordingly, superior simulated fibrosis reduction cannot independently establish pharmacological synergy.

### 2.12. Proposed temperature-dependent regulatory model

The temperature-associated research hypothesis was formulated around the interaction of:

- Heat-shock response pathways.
- Oxygen-dependent mitochondrial metabolism.
- Oxidative stress generation.
- DNA damage responses.
- Cardiomyocyte maturation and cell-cycle regulation.

Candidate molecular regulators included HSF1, HSPA1A, HSP90AA1, HIF1A, PPARGC1A, NOX4, ATM, TP53, FOXO3 and YAP1.

Temperature was not included as a numerical variable in the executed myocardial model because experimentally supported temperature-response coefficients were unavailable.

No predictions concerning therapeutic cooling or alteration of human body temperature were generated.

### 2.13. Statistical analysis

For each intervention scenario, the median, fifth percentile and ninety-fifth percentile of the five myocardial state variables were calculated.

Relative reduction in an adverse model index was calculated as:

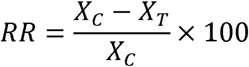

Where *X_C_* represents the control median and *X_T_* represents the intervention median.

No biological hypothesis-testing p-values were calculated because the simulated trajectories were not independent experimental subjects.

### 2.14. Ethical considerations

The numerical investigation did not involve recruitment of human participants, administration of investigational treatments or experimental animal procedures.

A personal clinical observation motivated the research but was not used to estimate model parameters.

No patient-level clinical data were incorporated into the numerical algorithms. Publication of identifiable clinical information or a formal case report would require appropriate consent and institutional or journal-specific ethical review.

## 3. Results

### 3.1. Comparative evolutionary genomic findings

The literature-informed genomic assessment identified extensive evolutionary conservation of human protein-coding and disease-associated genes in zebrafish.

Using the historical genomic counts presented in Table 1:

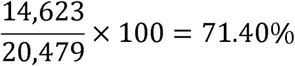

Similarly, the historical proportion of zebrafish protein-coding genes with identified human counterparts was:

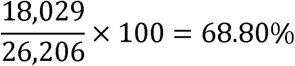

Figure 3 presents historical published orthology proportions.

**Figure 3.**
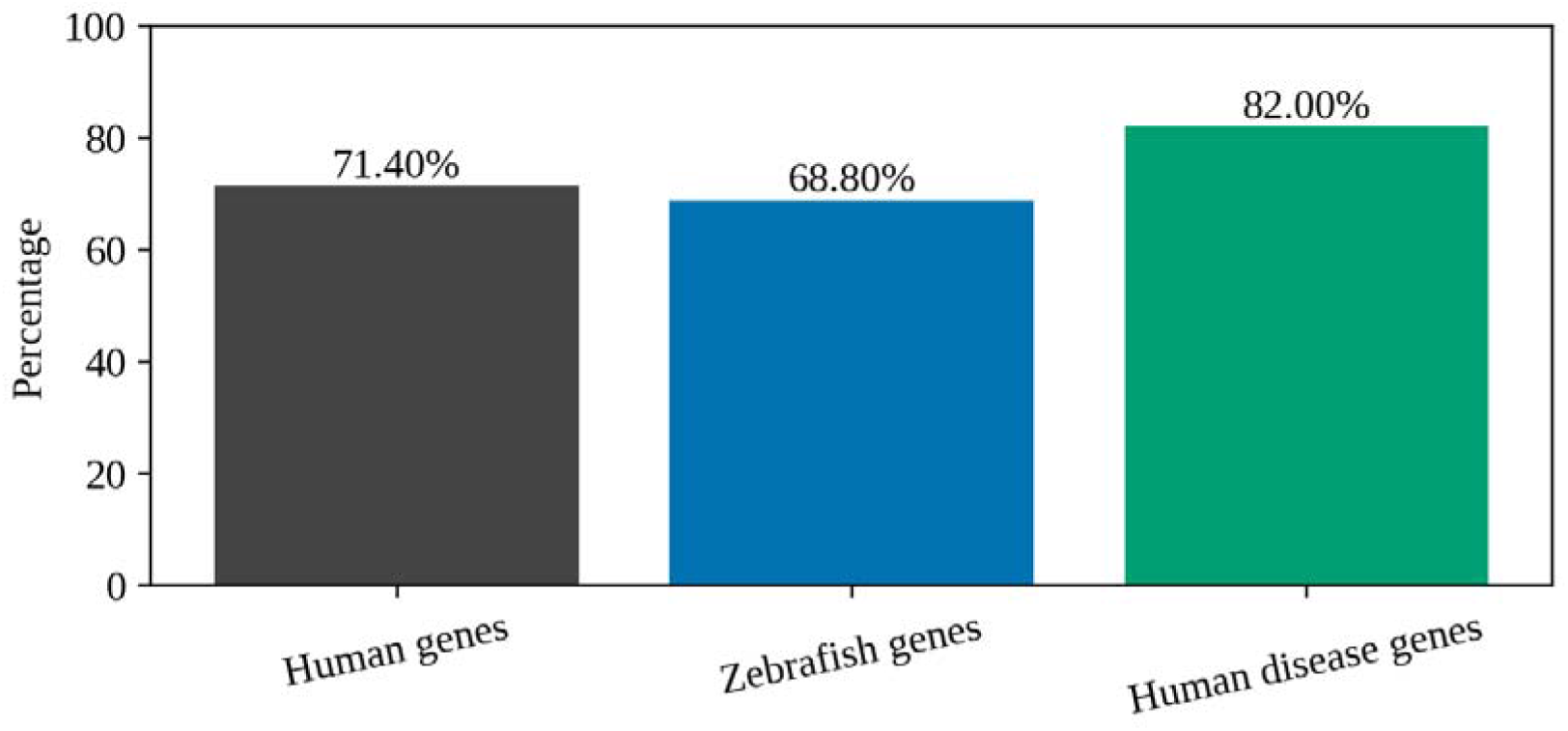
Historical published orthology proportions. These are not whole-genome sequence identity measurements or results of a new alignment. (Reconstructed from manuscript text or numerical data; original graphic unavailable.)

**Figure 4.**
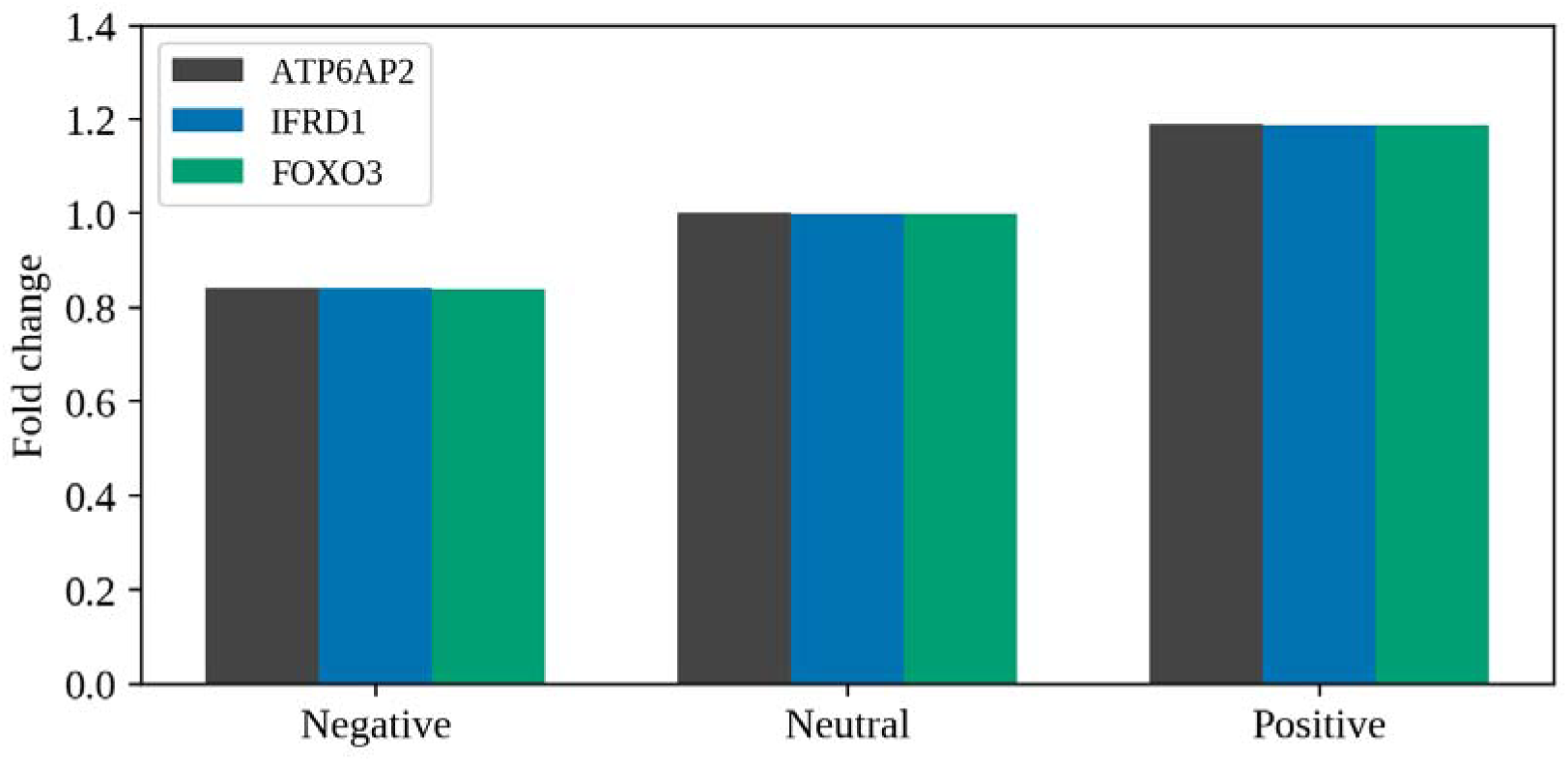
Monte Carlo scenario-dependent median expression fold changes. The three genes were assigned identical probability distributions. (Reconstructed from manuscript text or numerical data; original graphic unavailable.)

The reported proportion of human disease-associated genes possessing zebrafish counterparts was approximately 10.6 percentage points higher than the corresponding overall human protein-coding gene orthology proportion.

This descriptive difference supports the relevance of zebrafish as a disease model. It does not independently demonstrate evolutionary selection for disease-associated genes, because ascertainment and annotation biases may contribute to the observed proportions.

### 3.2. Comparative cardiac molecular target assessment

The initial target panel identified three genes associated with complementary biological functions.

The corresponding data are presented in Table 9.

**Table 9.** Comparative target assessment.

| **Gene** | **Protein** | **Biological relevance** | **Evidence status for combination** |
|---|---|---|---|
| ATP6AP2 | (Pro)renin receptor / V-ATPase accessory protein | Lysosomal regulation and Wnt-associated signalling | Unverified |
| IFRD1 | Interferon-related developmental regulator 1 | Transcription and injury-associated differentiation | Unverified |
| FOXO3 | Forkhead box O3 | Stress resistance, autophagy and metabolism | Mechanistic candidate; combination unverified |

No new protein sequence identity, orthology confidence or gene-specific structural conservation measurements were generated.

### 3.3. Gene-expression Monte Carlo simulation

The stochastic gene-expression algorithm generated 100,000 independent parameter sets per gene.

The median simulated expression fold changes were close to one under the neutral interaction scenario, approximately 0.84 under negative interaction assumptions and approximately 1.19 under positive interaction assumptions.

The corresponding data are presented in Table 10.

**Table 10.**
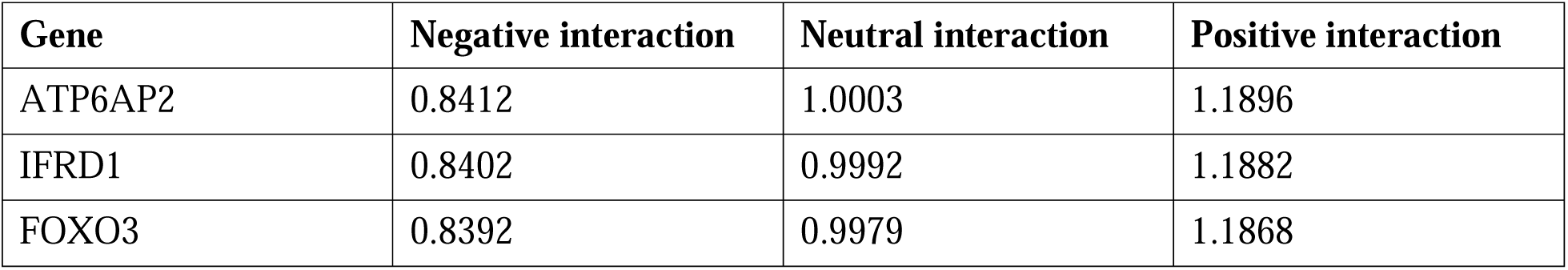
Simulated median gene-expression fold changes.

Figure 4 presents monte Carlo scenario-dependent median expression fold changes.

#### 3.3.1. Distribution of simulated gene-expression responses

The corresponding data are presented in Table 11.

**Table 11.** Fifth to ninety-fifth percentile ranges.

| **Gene** | **Negative** | **Neutral** | **Positive** |
|---|---|---|---|
| ATP6AP2 | 0.510–1.385 | 0.607–1.647 | 0.722–1.958 |
| IFRD1 | 0.511–1.380 | 0.608–1.642 | 0.723–1.952 |
| FOXO3 | 0.511–1.380 | 0.608–1.641 | 0.723–1.952 |

The percentile distributions overlapped substantially across the three interaction scenarios.

Even under positive interaction assumptions, some simulated combined expression values remained below the untreated reference because the individual molecular effects could be negative.

This illustrates the mathematical distinction between positive molecular interaction and net gene upregulation.

#### 3.3.2. Fraction of simulated expression increases

The corresponding data are presented in Table 12.

**Table 12.** Percentage of simulated values exceeding baseline expression.

| **Gene** | **Negative** | **Neutral** | **Positive** |
|---|---|---|---|
| ATP6AP2 | 29.147% | 50.039% | 70.685% |
| IFRD1 | 28.950% | 49.900% | 70.874% |
| FOXO3 | 29.051% | 49.727% | 70.789% |

Figure 5 presents fraction of simulated expression increases under assigned interaction distributions.

**Figure 5.**
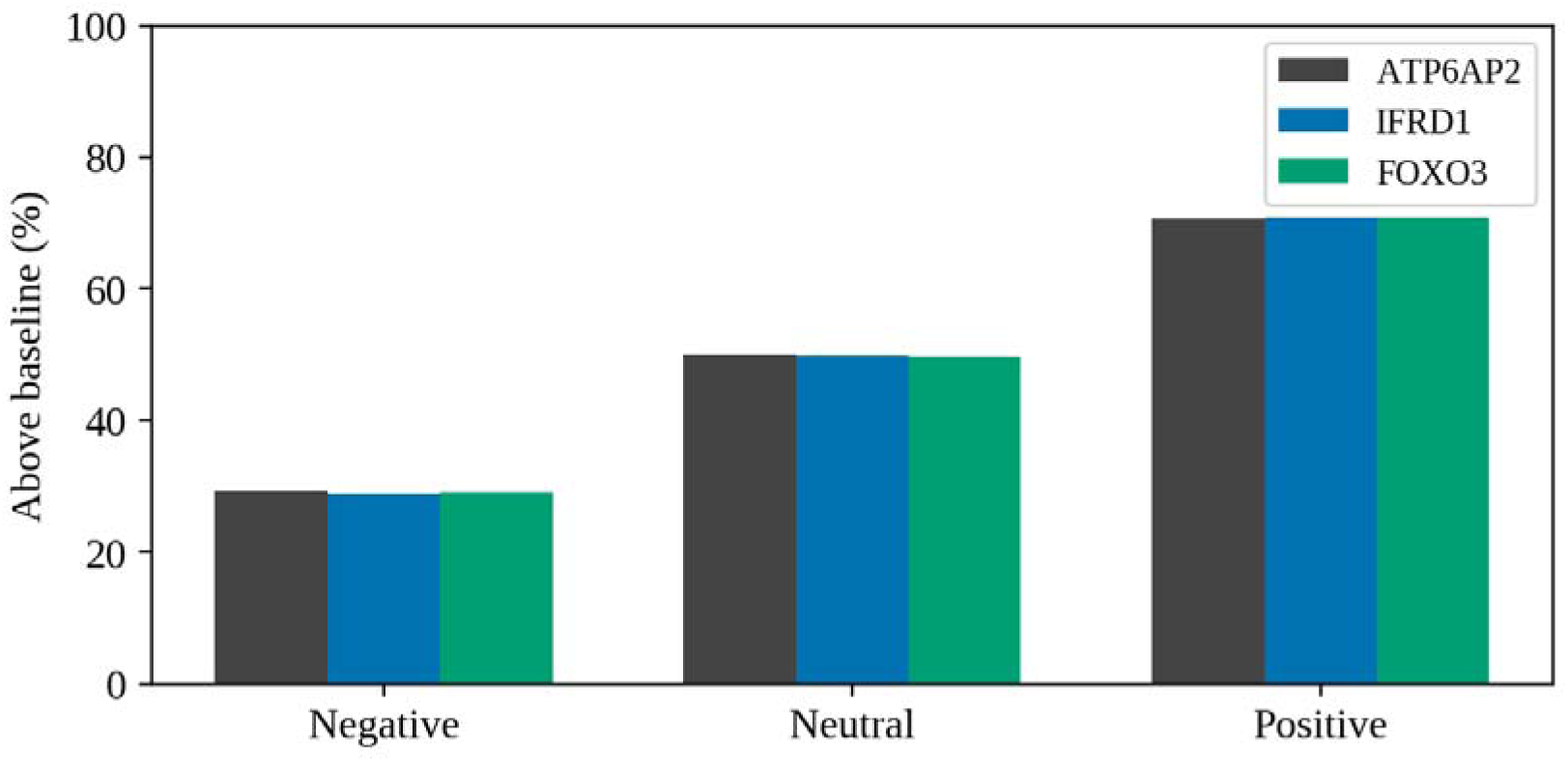
Fraction of simulated expression increases under assigned interaction distributions. These are not probabilities of biological response in patients. (Reconstructed from manuscript text or numerical data; original graphic unavailable.)

#### 3.3.3. Interpretation of gene-expression similarity

The close numerical similarity among ATP6AP2, IFRD1 and FOXO3 was expected because the three genes were assigned identical individual-effect and interaction distributions.

The minor differences among gene-specific medians arose from random sampling.

Consequently, the simulation did not identify one gene as more responsive than another.

FOXO3 remains a literature-informed mechanistic priority rather than a statistically superior target identified by the Monte Carlo algorithm.

### 3.4. Myocardial injury and restoration simulation

The nonlinear myocardial model generated 50,000 trajectories across five scenarios using 10,000 shared parameter sets.

All scenarios began with identical injury conditions. The corresponding data are presented in Table 13.

**Table 13.** Median myocardial state indices at day 60.

| **Scenario** | **Oxidative stress** | **Inflammation** | **Fibrosis** | **Viable tissue** | **Repair activity** |
|---|---|---|---|---|---|
| Human control | 0.1939 | 0.3199 | 0.4381 | 0.5592 | 0.2852 |
| Fisetin | 0.2164 | 0.1340 | 0.2416 | 0.5036 | 0.1409 |
| Resveratrol | 0.0696 | 0.1155 | 0.2337 | 0.6253 | 0.1274 |
| Combination | 0.0758 | 0.0471 | 0.1098 | 0.5907 | 0.0553 |
| Fish-like benchmark | 0.0156 | 0.0307 | 0.0143 | 0.9665 | 0.0545 |

The combined intervention produced the lowest inflammation and fibrosis indices among the four human scenarios.

However, the resveratrol-only scenario retained the highest viable tissue index among the human scenarios.

### 3.5. Oxidative stress dynamics

The initial oxidative stress index was assigned as 0.80 in all scenarios. The corresponding data are presented in Table 14.

**Table 14.** Temporal oxidative stress response.

| **Day** | **Control** | **Fisetin** | **Resveratrol** | **Combination** | **Fish-like** |
|---|---|---|---|---|---|
| 0 | 0.800 | 0.800 | 0.800 | 0.800 | 0.800 |
| 10 | 0.275 | 0.276 | 0.078 | 0.079 | 0.229 |
| 20 | 0.197 | 0.202 | 0.068 | 0.071 | 0.085 |
| 30 | 0.187 | 0.197 | 0.068 | 0.072 | 0.040 |
| 40 | 0.187 | 0.202 | 0.068 | 0.073 | 0.024 |
| 50 | 0.190 | 0.209 | 0.069 | 0.074 | 0.018 |
| 60 | 0.194 | 0.216 | 0.070 | 0.076 | 0.016 |

Figure 6 presents simulated oxidative stress dynamics over 60 model days.

**Figure 6.**
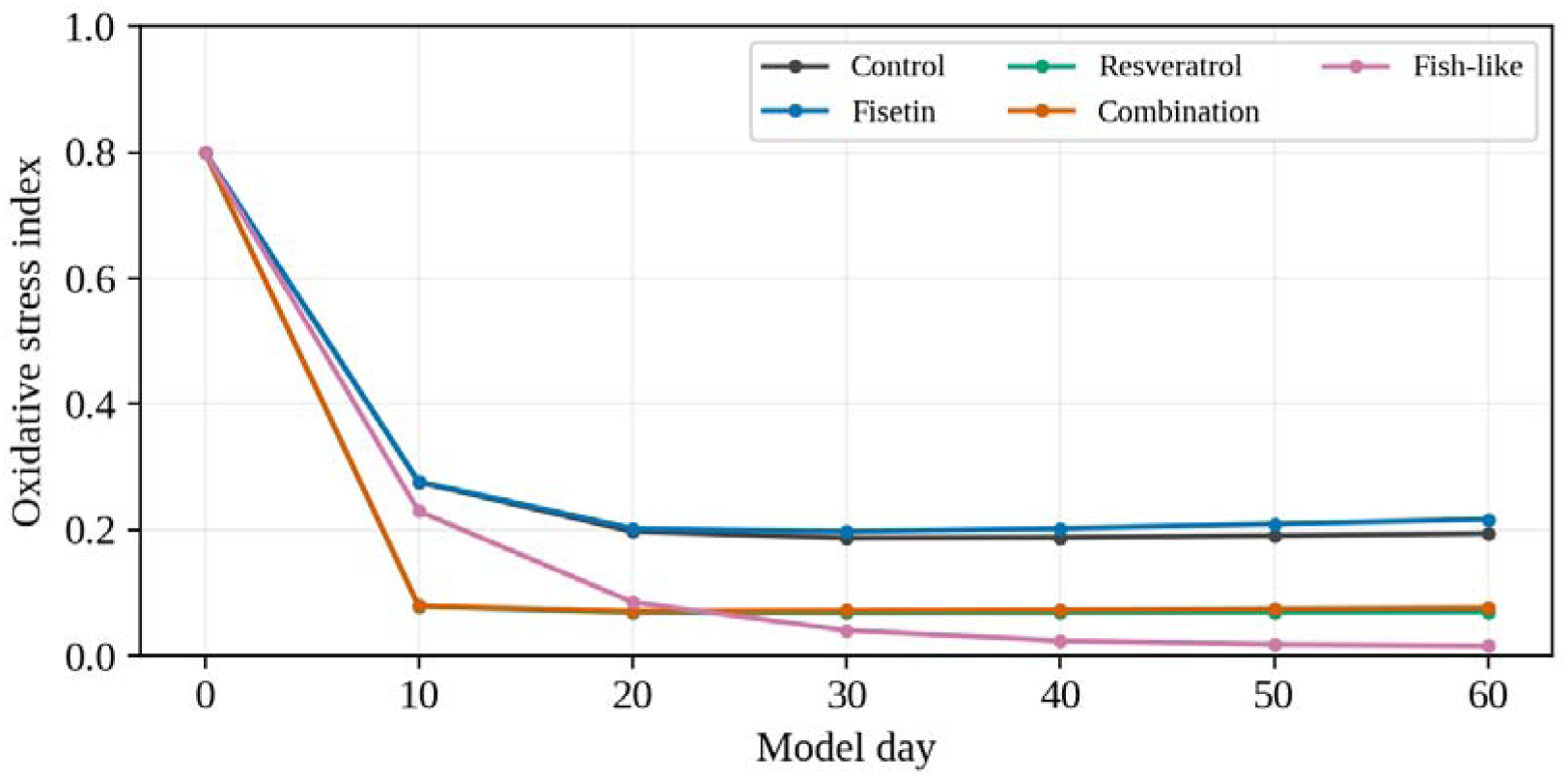
Simulated oxidative stress dynamics over 60 model days. (Reconstructed from manuscript text or numerical data; original graphic unavailable.)

At day 60, the combination reduced the oxidative stress index by approximately 60.9% relative to the untreated model.

The resveratrol-only scenario produced a slightly lower oxidative stress index than the combination.

This result arose from the assumed oxidative stress clearance mechanism and feedback from viable myocardial tissue.

### 3.6. Inflammatory response dynamics

The untreated model exhibited an initial increase in inflammation, followed by gradual reduction and stabilization.

The corresponding data are presented in Table 15.

**Table 15.**
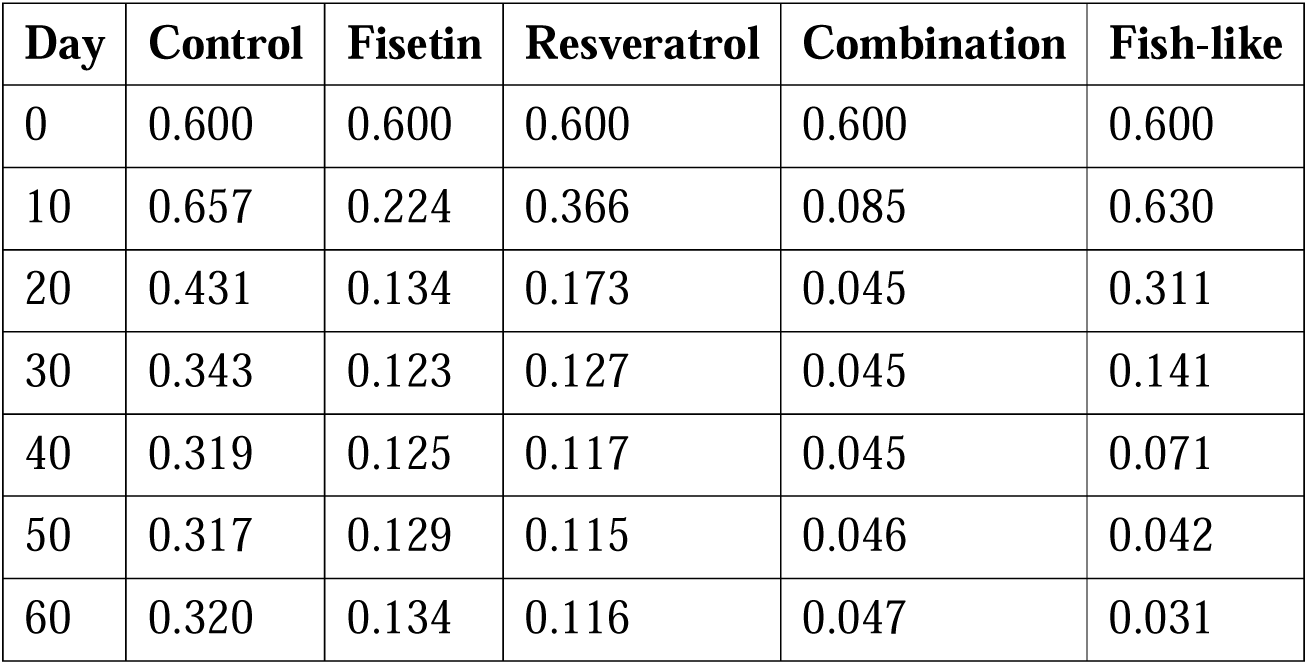
Temporal inflammatory response.

| **Day** | **Control** | **Fisetin** | **Resveratrol** | **Combination** | **Fish-like** |
|---|---|---|---|---|---|
| 0 | 0.600 | 0.600 | 0.600 | 0.600 | 0.600 |
| 10 | 0.657 | 0.224 | 0.366 | 0.085 | 0.630 |
| 20 | 0.431 | 0.134 | 0.173 | 0.045 | 0.311 |
| 30 | 0.343 | 0.123 | 0.127 | 0.045 | 0.141 |
| 40 | 0.319 | 0.125 | 0.117 | 0.045 | 0.071 |
| 50 | 0.317 | 0.129 | 0.115 | 0.046 | 0.042 |
| 60 | 0.320 | 0.134 | 0.116 | 0.047 | 0.031 |

Figure 7 presents simulated inflammatory activation and resolution.

**Figure 7.**
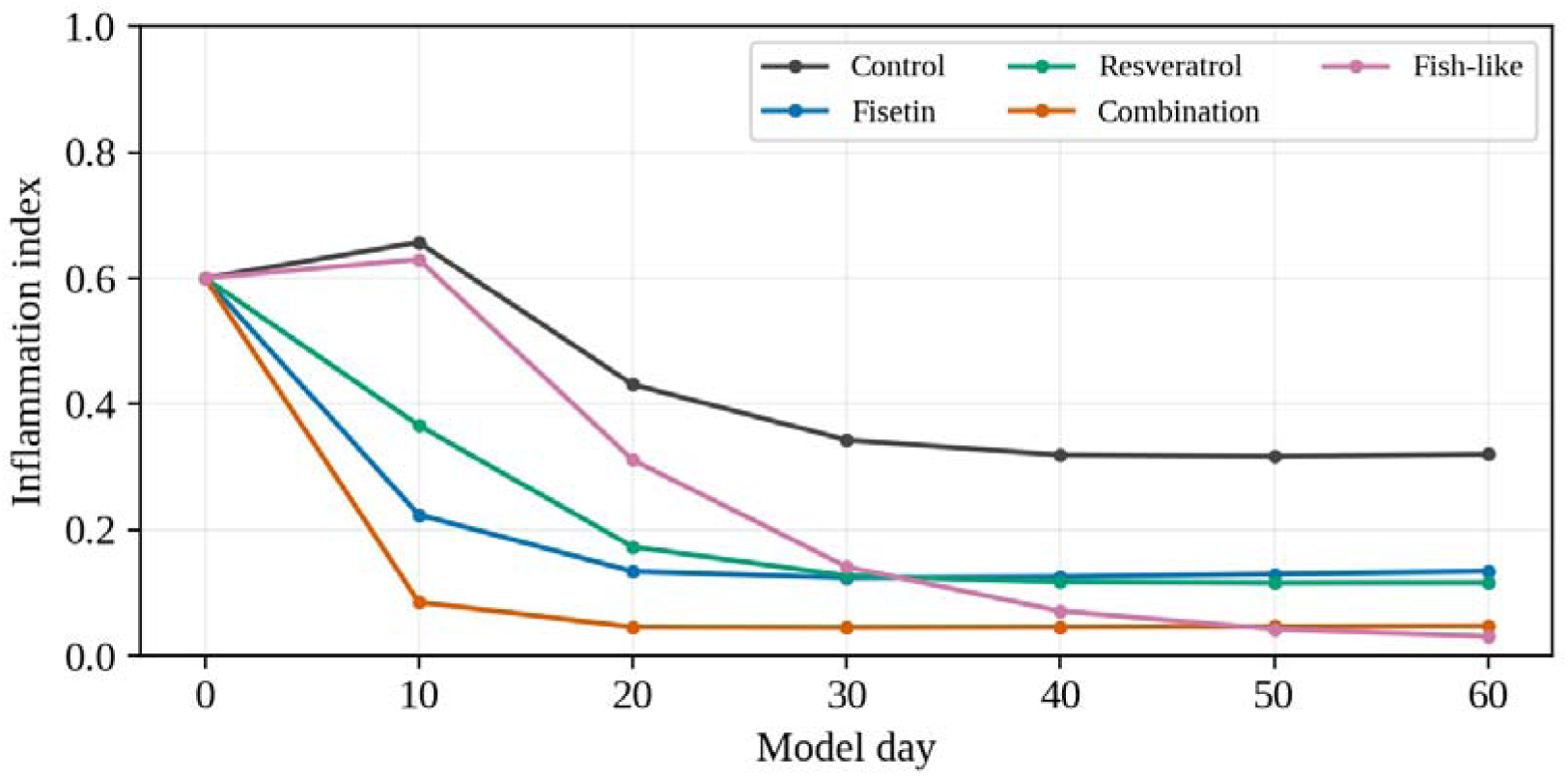
Simulated inflammatory activation and resolution. (Reconstructed from manuscript text or numerical data; original graphic unavailable.)

The combination reduced the day-60 inflammation index by approximately 85.3% relative to control.

The fish-like benchmark exhibited relatively high early inflammatory activity before substantial resolution.

This pattern illustrates the potential importance of distinguishing early repair-associated inflammation from persistent pathological inflammation.

### 3.7. Fibrosis and extracellular matrix remodelling

Fibrosis increased during the early phase in all five scenarios, although its subsequent resolution differed.

The corresponding data are presented in Table 16.

**Table 16.**
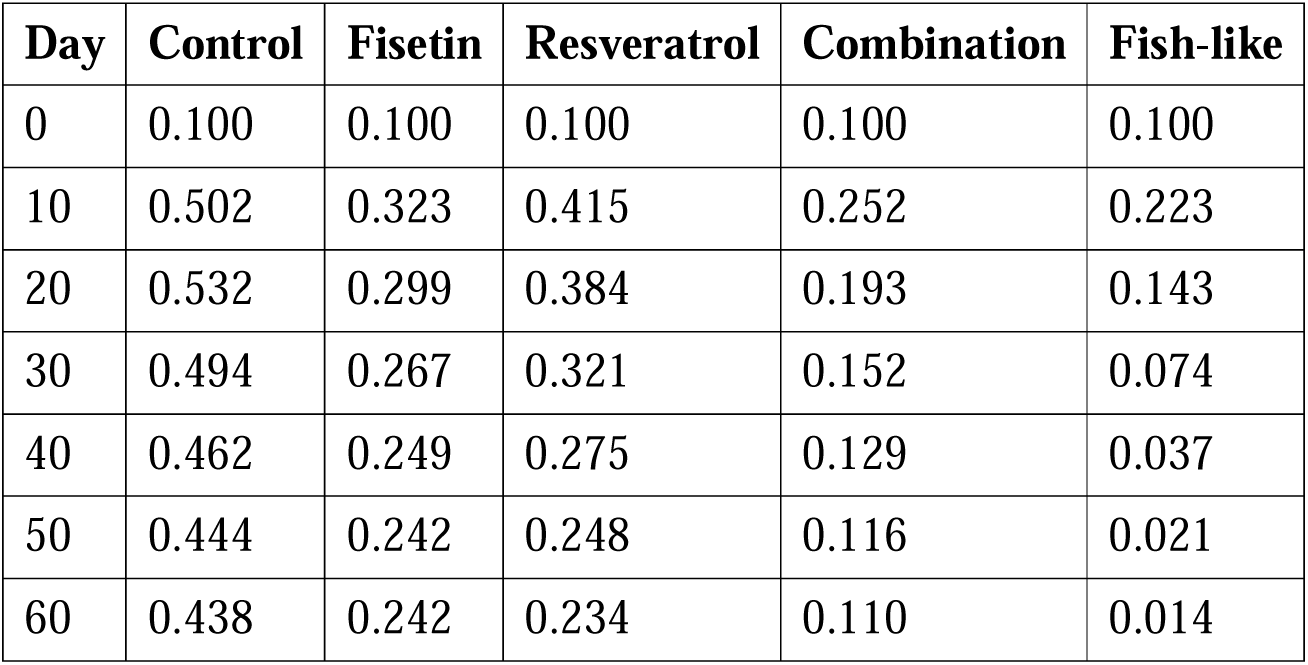
Temporal fibrosis indices.

| **Day** | **Control** | **Fisetin** | **Resveratrol** | **Combination** | **Fish-like** |
|---|---|---|---|---|---|
| 0 | 0.100 | 0.100 | 0.100 | 0.100 | 0.100 |
| 10 | 0.502 | 0.323 | 0.415 | 0.252 | 0.223 |
| 20 | 0.532 | 0.299 | 0.384 | 0.193 | 0.143 |
| 30 | 0.494 | 0.267 | 0.321 | 0.152 | 0.074 |
| 40 | 0.462 | 0.249 | 0.275 | 0.129 | 0.037 |
| 50 | 0.444 | 0.242 | 0.248 | 0.116 | 0.021 |
| 60 | 0.438 | 0.242 | 0.234 | 0.110 | 0.014 |

Figure 8 presents simulated fibrosis formation and resolution over the 60-day model period. The corresponding data are presented in Table 17.

**Figure 8.**
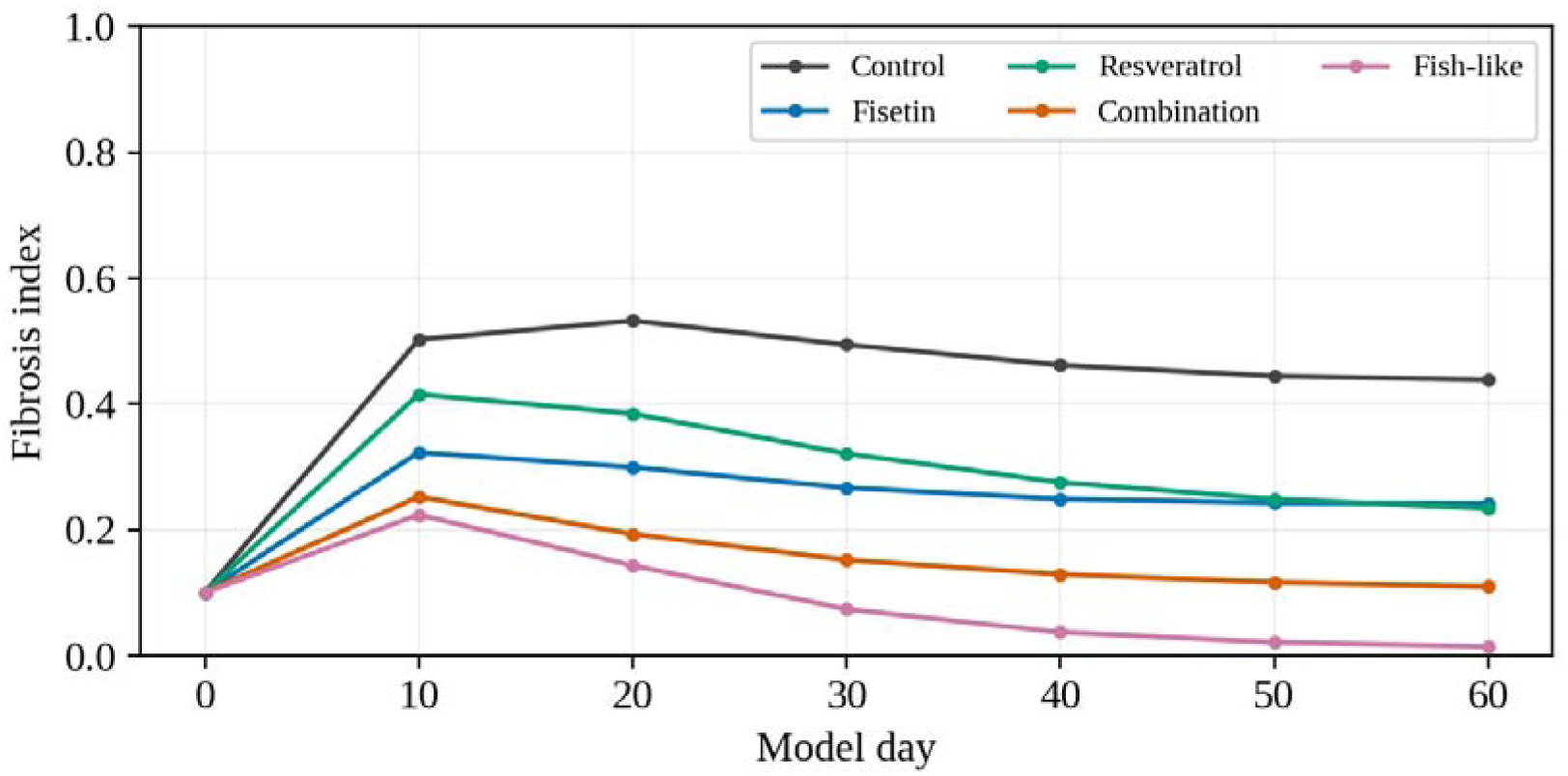
Simulated fibrosis formation and resolution over the 60-day model period. (Reconstructed from manuscript text or numerical data; original graphic unavailable.)

**Table 17.** Day-60 fibrosis reduction relative to control.

| **Intervention** | **Relative reduction** |
|---|---|
| Fisetin | 44.85% |
| Resveratrol | 46.66% |
| Combination | 74.94% |
| Fish-like benchmark | 96.73% |

The combination produced the greatest fibrosis reduction among the human intervention scenarios.

However, the combination fibrosis index remained slightly above its initial value of 0.10, indicating incomplete resolution within the model.

### 3.8. Viable myocardial tissue dynamics

The viable myocardial tissue index was initialized at 0.65. The corresponding data are presented in Table 18.

**Table 18.** Temporal viable tissue indices.

| **Day** | **Control** | **Fisetin** | **Resveratrol** | **Combination** | **Fish-like** |
|---|---|---|---|---|---|
| 0 | 0.650 | 0.650 | 0.650 | 0.650 | 0.650 |
| 10 | 0.598 | 0.592 | 0.629 | 0.624 | 0.798 |
| 20 | 0.590 | 0.573 | 0.634 | 0.620 | 0.908 |
| 30 | 0.584 | 0.555 | 0.634 | 0.614 | 0.946 |
| 40 | 0.576 | 0.538 | 0.632 | 0.606 | 0.960 |
| 50 | 0.568 | 0.521 | 0.629 | 0.599 | 0.965 |
| 60 | 0.559 | 0.504 | 0.625 | 0.591 | 0.966 |

Figure 9 presents simulated viable myocardial tissue trajectories.

**Figure 9.**
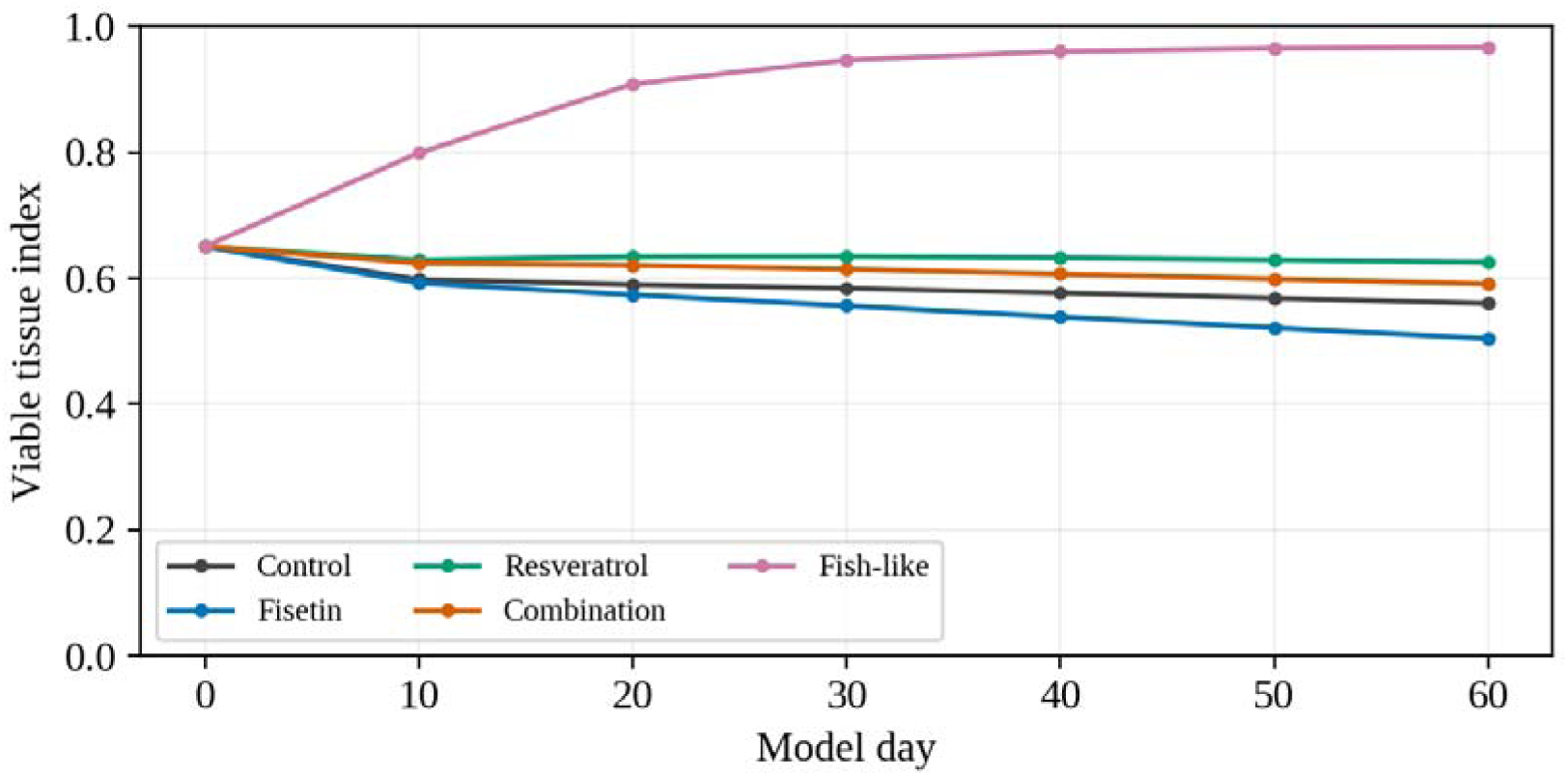
Simulated viable myocardial tissue trajectories. The fish-like benchmark has a deliberately increased regeneration coefficient. (Reconstructed from manuscript text or numerical data; original graphic unavailable.)

The combination produced a viable tissue index approximately 5.6% higher than the untreated control at day 60.

Resveratrol alone produced an index approximately 11.8% higher than the untreated control. However, all four human scenarios remained below their initial viable tissue index of 0.65.

Thus, the model demonstrated relative tissue preservation in the combination and resveratrol scenarios, but not net myocardial regeneration above baseline.

The fish-like benchmark was the only scenario demonstrating substantial net restoration above the initial tissue index.

### 3.9. Repair-associated activity

The corresponding data are presented in Table 19.

**Table 19.**
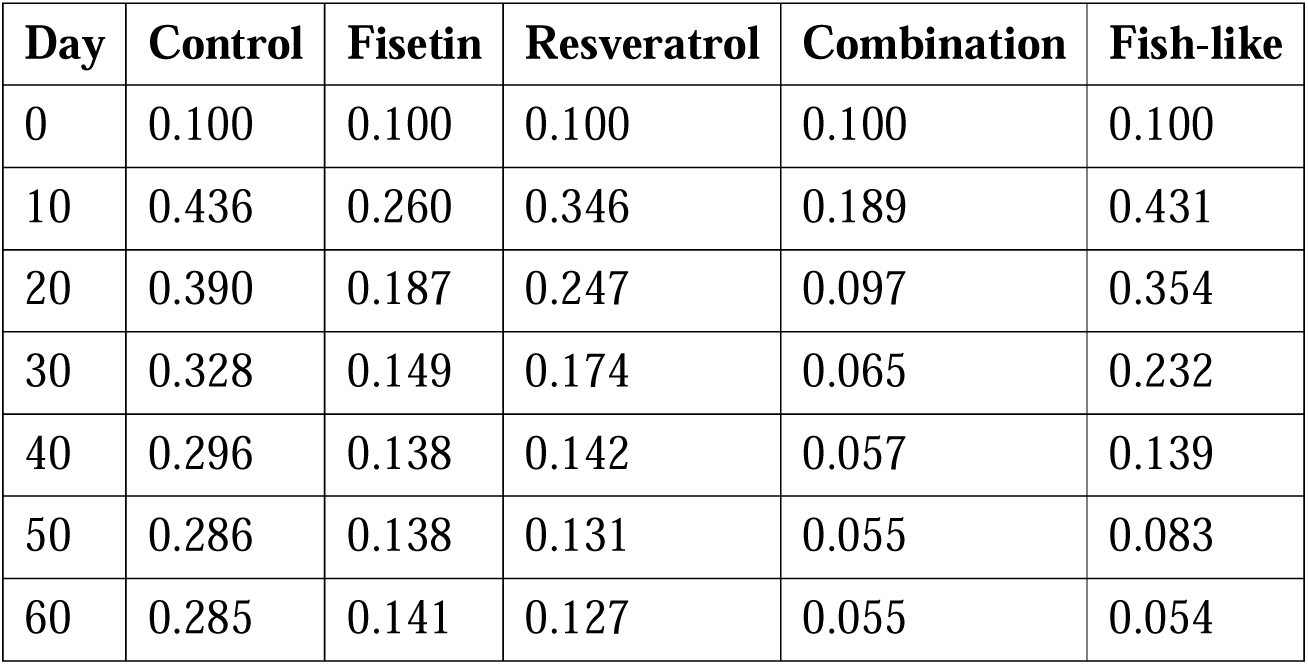
Temporal repair-associated activity.

Figure 10 presents repair-associated activity generated by the assumed inflammation-dependent activation and termination equations.

**Figure 10.**
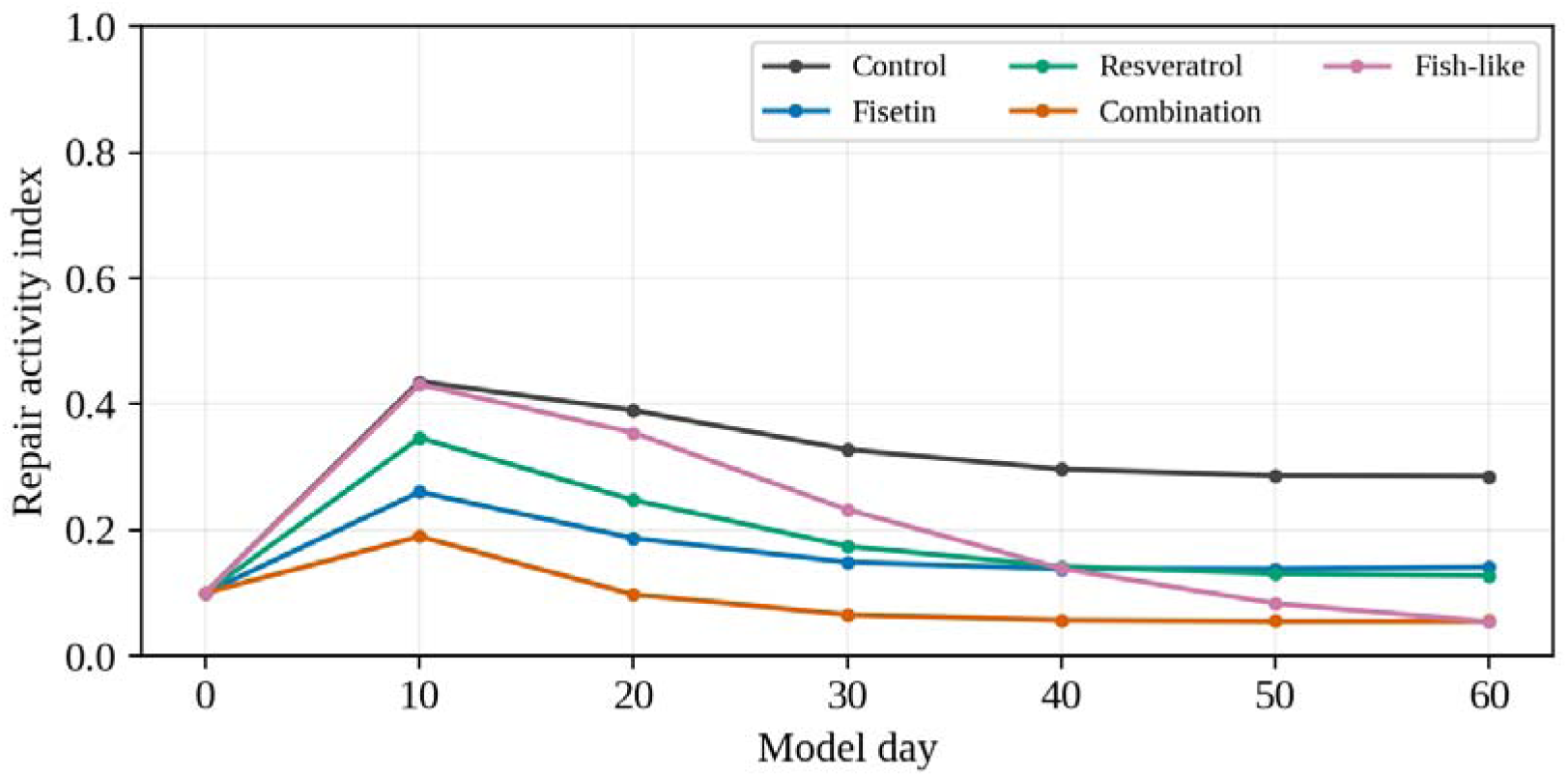
Repair-associated activity generated by the assumed inflammation-dependent activation and termination equations. (Reconstructed from manuscript text or numerical data; original graphic unavailable.)

The combination exhibited relatively low repair-associated activity throughout the later simulation period.

Although the fish-like benchmark reached a similar repair activity index at day 60, its earlier repair response and higher regenerative coefficient resulted in substantially greater tissue restoration.

This finding emphasizes that a single late-stage repair marker cannot adequately represent the entire regenerative process.

### 3.10. Sensitivity analysis of day-60 outcomes

The corresponding data are presented in Table 20.

**Table 20.** Fifth to ninety-fifth percentile ranges of myocardial state indices.

| **Scenario** | **Oxidative stress** | **Inflammation** | **Fibrosis** | **Viable tissue** | **Repair activity** |
|---|---|---|---|---|---|
| Control | 0.185–0.202 | 0.305–0.334 | 0.425–0.452 | 0.539–0.581 | 0.275–0.295 |
| Fisetin | 0.201–0.231 | 0.125–0.143 | 0.230–0.254 | 0.469–0.540 | 0.133–0.149 |
| Resveratrol | 0.068–0.071 | 0.114–0.118 | 0.224–0.249 | 0.616–0.633 | 0.125–0.131 |
| Combination | 0.073–0.079 | 0.045–0.049 | 0.104–0.119 | 0.573–0.607 | 0.053–0.057 |
| Fish-like | 0.010–0.025 | 0.021–0.046 | 0.010–0.021 | 0.947–0.980 | 0.037–0.076 |

The sensitivity intervals indicate that the numerical scenario differences persisted across the sampled ±30% rate multipliers.

Nevertheless, this sensitivity analysis does not establish robustness to alternative biological network structures, different compound mechanisms or different parameter distributions.

### 3.11. Integrated myocardial restoration profile

Figure 11 presents multidimensional comparison of simulated myocardial outcomes.

**Figure 11.**
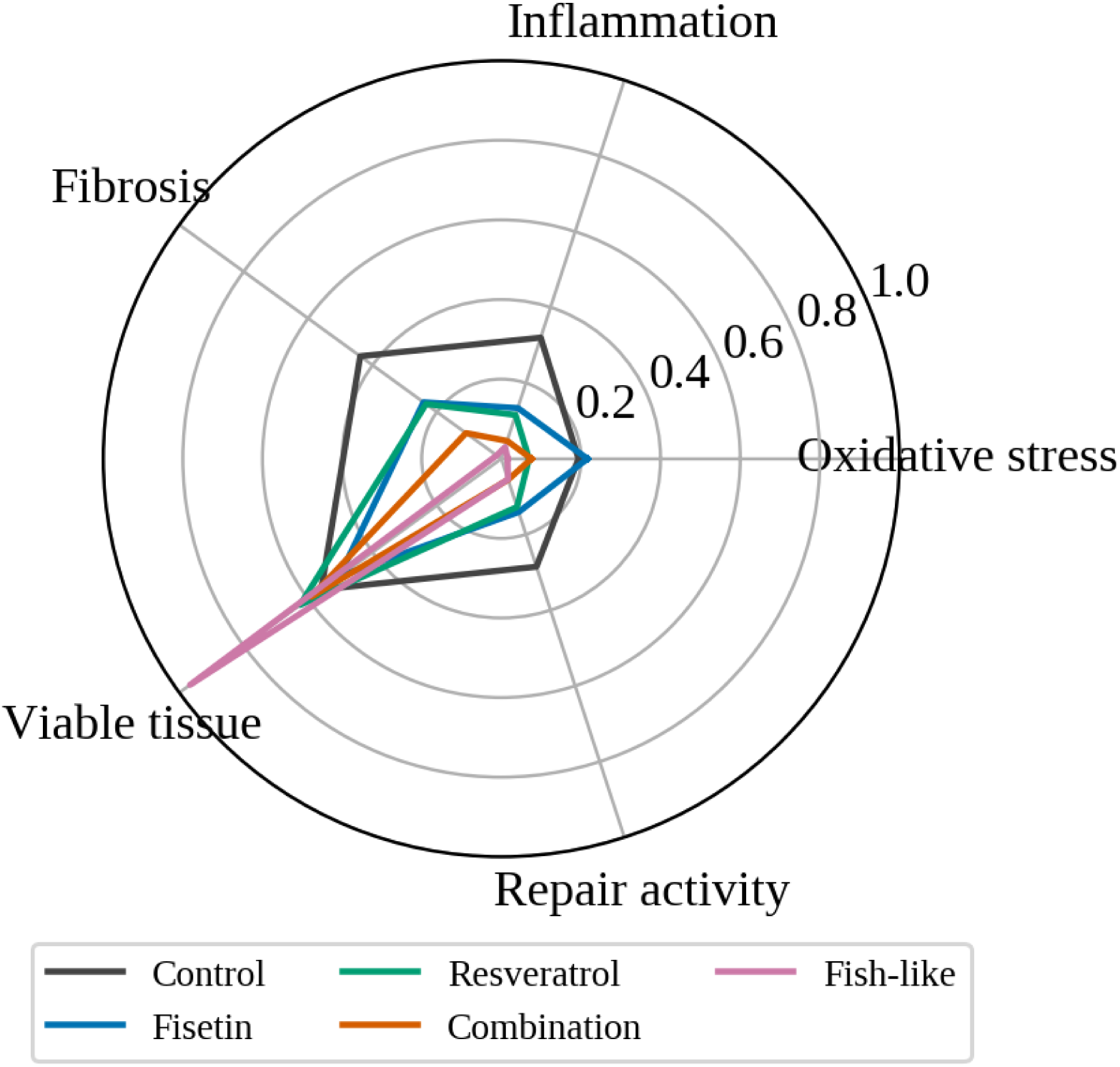
Multidimensional comparison of simulated myocardial outcomes. Lower oxidative stress, inflammation and fibrosis are generally favourable within this model, whereas higher viable tissue is favourable. Repair activity is time-dependent and cannot be classified as uniformly beneficial or harmful. (Reconstructed from manuscript text or numerical data; original graphic unavailable.)

The integrated results demonstrate that no single human intervention scenario optimized every state variable.

The combination performed best for inflammation and fibrosis, whereas resveratrol alone performed best for viable tissue and oxidative stress.

### 3.12. Exploratory interaction assessment

Applying the Bliss equation descriptively to the relative reduction in the day-60 fibrosis index:

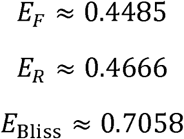

The observed combination reduction within the mathematical model was:

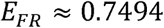

Therefore:

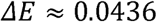

This corresponds to approximately 4.36 percentage points above the descriptive Bliss expectation. Figure 12 presents post hoc descriptive comparison of model-derived fibrosis reductions.

**Figure 12.**
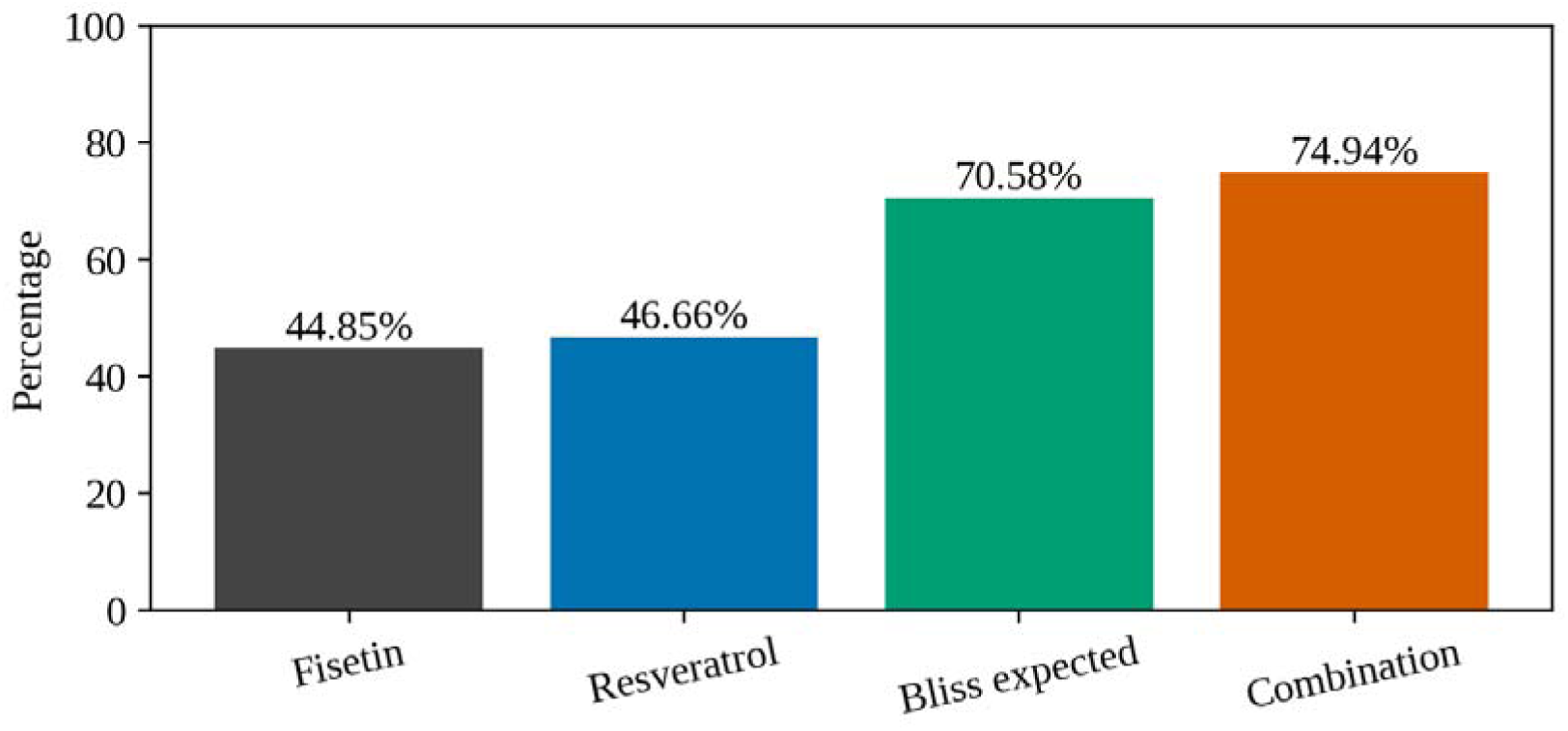
Post hoc descriptive comparison of model-derived fibrosis reductions. This is not experimental evidence of pharmacological synergy. (Reconstructed from manuscript text or numerical data; original graphic unavailable.)

This comparison was calculated from the existing scenario medians. It was not a prespecified statistical synergy test in the original simulation.

Because fibrosis is a dynamically coupled model state rather than an experimentally measured independent fractional response, the result should be interpreted only as an exploratory indication of nonlinear combined behaviour.

### 3.13. Evolutionary regenerative benchmark comparison

The fish-like benchmark demonstrated a day-60 viable tissue index of 0.9665 compared with 0.5907 for the combined human intervention scenario.

The combination therefore did not reproduce the regenerative behaviour of the fish-like benchmark. The principal mathematical distinction was the regeneration coefficient:

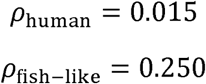

This coefficient directly influenced both tissue restoration and fibrosis clearance.

The findings suggest that increasing cellular protection alone may be insufficient to reproduce a regenerative phenotype unless the underlying tissue replacement and matrix-resolution mechanisms are also altered.

This is a conclusion about the model structure, not evidence that a corresponding molecular intervention has been discovered.

### 3.14. Temperature-associated analysis results

No numerical temperature-dependent results were generated.

The present study identified temperature-associated molecular targets and formulated a comparative research hypothesis, but did not establish a quantitative relationship between temperature and regenerative capacity.

### 3.15. Computational integrity and execution status

The corresponding data are presented in Table 21.

**Table 21.**
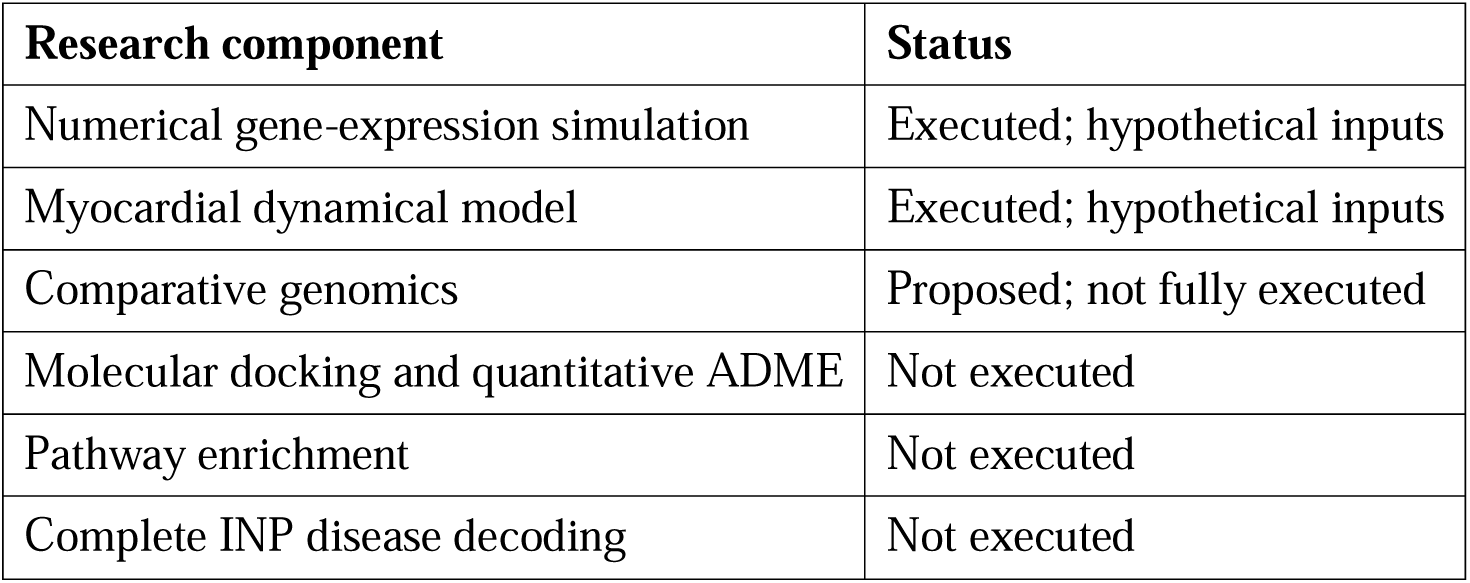
INP research execution audit.

The external simulation scripts and numerical result files were inspected during preparation of this manuscript. Their recorded results were used to construct the tables and figures.

The complete INP scientific validation gate has not been passed.

## 4. Discussion

### 4.1. Principal findings

The present investigation developed an exploratory computational framework connecting evolutionary cardiac regeneration, myocardial injury-associated molecular failures and the potential complementary pharmacological activities of fisetin and trans-resveratrol.

Three principal observations emerged from the numerical models.

First, the stochastic gene-expression simulation demonstrated that positive molecular interaction assumptions can shift combined expression distributions above the untreated reference. However, such shifts were determined by the assigned interaction distributions and did not establish actual ATP6AP2, IFRD1 or FOXO3 activation. (Tables 10–12; Figures 4–5).

Second, the nonlinear myocardial model demonstrated greater suppression of inflammation and fibrosis under combined intervention than under either individual intervention. (Tables 13–17; Figures 6–8).

Third, the combination did not produce net myocardial regeneration and was inferior to the resveratrol-only scenario in preserving the viable tissue index. (Table 18; Figure 9).

Collectively, these findings highlight the importance of distinguishing molecular protection, functional preservation and genuine tissue regeneration.

### 4.2. Evolutionary conservation does not necessarily imply regenerative equivalence

The extensive conservation of vertebrate genes between zebrafish and humans supports the use of zebrafish for investigating human disease mechanisms [4].

However, the presence of orthologous genes does not establish equivalent expression patterns, protein abundance, tissue-specific activity or physiological outcomes.

Evolutionary divergence may occur through changes in:

- Gene promoters and enhancers.
- Transcription factor accessibility.
- Epigenetic modifications.
- Gene duplication and functional specialization.
- Protein–protein interaction networks.
- Developmental maturation.
- Cell-type composition and tissue microenvironment.

Consequently, the adult human heart may retain components of ancestral regenerative molecular machinery while exhibiting restricted activation or altered coordination of those components.

The present research proposes that comparative regulatory analysis may be more informative than sequence conservation alone when investigating myocardial regeneration.

### 4.3. ATP6AP2 and lysosomal restoration

ATP6AP2 represents an interesting candidate because of its association with vacuolar ATPase function, lysosomal acidification and intracellular signalling.

Following myocardial injury, damaged mitochondria, misfolded proteins and oxidatively modified cellular components must be removed or repaired.

Lysosomal dysfunction can impair autophagic turnover and contribute to the accumulation of damaged cellular material.

Figure 13 presents conceptual ATP6AP2-associated lysosomal quality-control mechanism.

**Figure 13.**
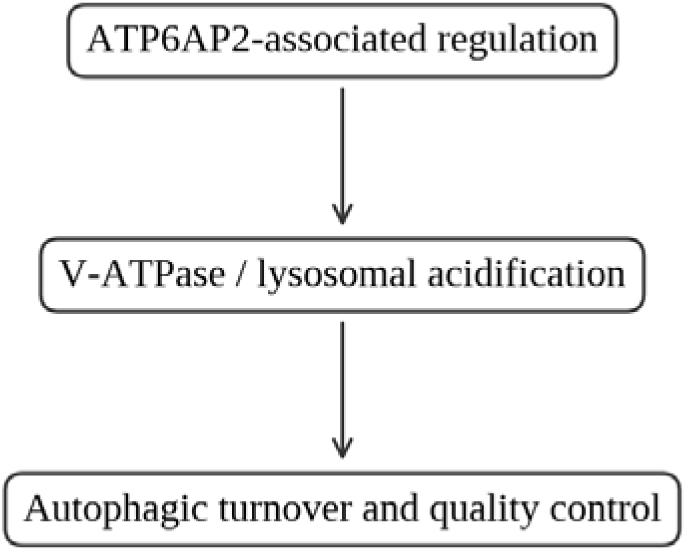
Conceptual ATP6AP2-associated lysosomal quality-control mechanism. Direct modulation by the investigated combination remains unverified. (Reconstructed from manuscript text or numerical data; original graphic unavailable.)

A potential research hypothesis is that appropriate ATP6AP2-associated lysosomal regulation could improve the removal of damaged cellular components and support myocardial homeostasis.

Nevertheless, ATP6AP2 also participates in pathways associated with pathological cardiovascular remodelling. Therefore, simply increasing its expression may not produce a favourable outcome.

Future experiments should assess lysosomal pH, V-ATPase function, autophagic flux and ATP6AP2 protein abundance rather than relying exclusively on transcript expression.

### 4.4. IFRD1 and injury-responsive transcription

IFRD1 is an exploratory candidate for understanding how injury-responsive transcriptional programmes influence cellular differentiation and tissue plasticity.

A fundamental requirement for cardiac regeneration is the ability of surviving cells to modify their differentiated state sufficiently to participate in repair without permanently losing their specialized function.

In zebrafish, cardiomyocyte dedifferentiation and subsequent proliferation contribute to myocardial replacement [1–3].

Whether IFRD1 participates directly in the corresponding human cardiomyocyte transition remains unresolved.

The present simulation did not identify a specific fisetin–IFRD1 or resveratrol–IFRD1 molecular interaction.

Experimental investigation should therefore determine whether IFRD1 expression changes following compound exposure and whether such changes are causally associated with improved repair-associated cellular behaviour.

### 4.5. FOXO3, mitochondrial regulation and cellular stress resistance

FOXO3 represents a particularly relevant candidate for investigating the relationship between metabolic regulation and myocardial stress resistance.

FOXO3-dependent transcription can influence antioxidant defence, autophagy, apoptosis and cell-cycle regulation.

Its functional activity is determined by several upstream regulatory mechanisms, including AKT-dependent phosphorylation, AMPK-associated signalling and SIRT1-associated deacetylation.

Figure 14 presents simplified FOXO3 regulatory network.

**Figure 14.**
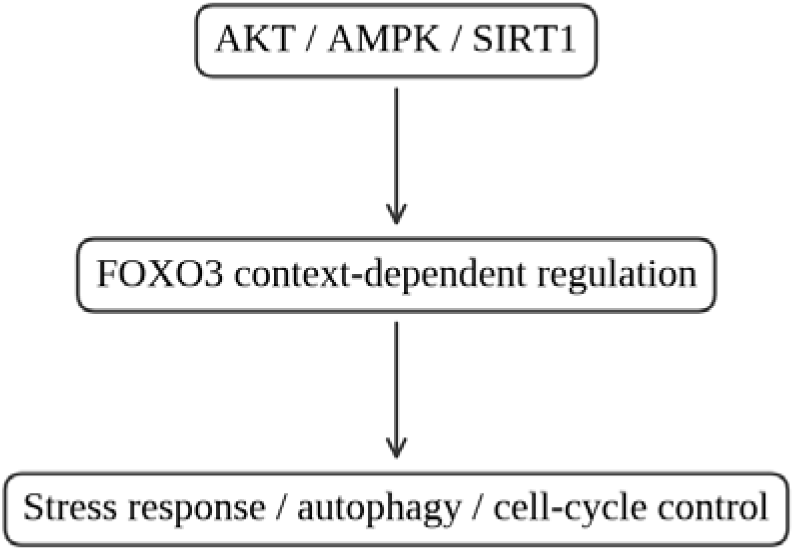
Simplified FOXO3 regulatory network. Upstream signalling can have activating or inhibitory effects depending on modification site and cellular context. (Reconstructed from manuscript text or numerical data; original graphic unavailable.)

FOXO3 activation may contribute to cellular protection under particular conditions, but sustained or excessive activity may also influence apoptosis and cell-cycle arrest.

Accordingly, a FOXO3-associated protective response should not automatically be interpreted as a regenerative proliferative response.

### 4.6. Fisetin, cellular senescence and cardiac fibrosis

Cellular senescence is characterized by persistent alterations in cell-cycle regulation, metabolic activity and secretory behaviour.

Senescent cells can produce inflammatory cytokines, chemokines and matrix-modifying factors collectively associated with the senescence-associated secretory phenotype.

Persistent accumulation of senescent cells may contribute to age-associated tissue dysfunction and pathological fibrosis.

Fisetin has been investigated as a candidate senotherapeutic molecule [9].

However, the selective removal of senescent cells is distinct from the general suppression of inflammatory signalling. Senescent cells can also participate in beneficial short-term wound-healing responses.

The myocardial model represented fisetin only as an increase in inflammatory clearance. It did not explicitly simulate senescent cell populations, selective senolysis or senescence-associated cytokine secretion.

Therefore, the observed reduction in model fibrosis cannot be attributed specifically to senolytic activity.

Future extensions should incorporate separate populations of healthy, injured, senescent and proliferating cells.

### 4.7. Resveratrol and myocardial metabolic preservation

Resveratrol-associated metabolic signalling provides a rationale for investigating mitochondrial protection during myocardial injury. Translation must account for its limited parent-compound exposure [10].

Mitochondrial dysfunction can increase reactive oxygen species generation, impair ATP production and activate cellular death pathways.

In the numerical model, resveratrol was represented as an increase in oxidative stress clearance.

This assumption produced substantial reductions in oxidative stress and relative preservation of viable tissue.

Nevertheless, the model did not represent mitochondrial respiratory complexes, ATP synthesis, resveratrol metabolites, tissue exposure or direct SIRT1 and AMPK activity.

The numerical findings therefore support the investigation of oxidative stress reduction as a systems-level mechanism, rather than establish the actual magnitude of resveratrol-mediated cardioprotection.

### 4.8. Combined molecular activity and the distinction between synergy and complementarity

The combined intervention reduced the simulated inflammation and fibrosis indices more strongly than either individual intervention.

The descriptive Bliss comparison suggested an excess fibrosis reduction of approximately 4.36 percentage points over the independent-effect expectation. (Figure 12).

However, the model did not contain a molecular interaction coefficient connecting fisetin and resveratrol.

The combined outcome emerged because oxidative stress influenced inflammation, which subsequently influenced fibrosis.

This illustrates how two interventions acting at different positions in a coupled network can produce nonlinear combined effects without requiring direct molecular synergy.

Figure 15 presents complementary intervention positions in the coupled myocardial failure network.

**Figure 15.**
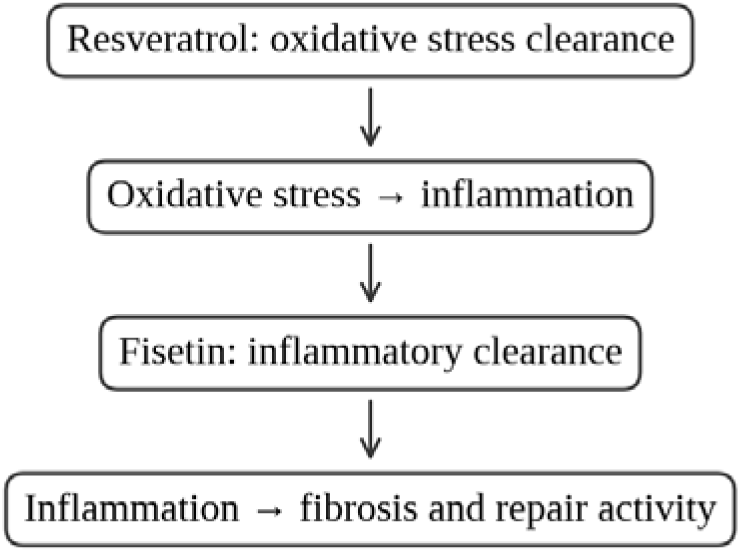
Complementary intervention positions in the coupled myocardial failure network. Inhibitory lines represent assumed model effects. (Reconstructed from manuscript text or numerical data; original graphic unavailable.)

Experimental concentration-response matrices are required to determine whether the compounds demonstrate reproducible synergy under Bliss, Loewe additivity, highest-single-agent or other suitable interaction frameworks.

### 4.9. Inflammation as a dual regulator of myocardial repair

One of the most informative mathematical observations was that the combination reduced inflammation and fibrosis but did not maximize myocardial tissue viability.

This outcome arose because inflammatory activity was assigned two functions:

1. Promotion of fibrotic accumulation.
2. Stimulation of repair-associated activity.

Suppressing inflammation consequently reduced both pathological fibrosis and the model’s repair stimulus.

Biologically, inflammatory responses following myocardial injury are complex and temporally regulated. Early inflammatory activity contributes to clearance of damaged tissue and recruitment of repair-associated cells. Persistent or dysregulated inflammation may subsequently contribute to adverse remodelling.

The model supports the importance of investigating the timing of intervention rather than assuming that maximal suppression of inflammation is always desirable.

This hypothesis requires more realistic models incorporating immune cell populations, cytokine dynamics and stage-dependent intervention effects.

### 4.10. Why the combination did not reproduce zebrafish-like regeneration

The simulated combination preserved tissue relative to the untreated control but did not restore viable tissue above the initial injury state.

The fish-like benchmark achieved substantial restoration because its regenerative coefficient was deliberately increased. (Table 13; Figure 9).

This distinction identifies a limitation of the intervention model: fisetin and resveratrol were assigned protective effects but were not assigned direct enhancement of the intrinsic myocardial regeneration coefficient.

In future studies, any compound-induced modification of regenerative capacity should be estimated from experimental measurements of cardiomyocyte division, lineage contribution, maturation and functional integration.

Merely increasing the model regeneration coefficient to obtain favourable results would not constitute scientific evidence.

### 4.11. Temperature and metabolic regulation as evolutionary variables

The hypothesis that temperature-associated physiology contributes to differences between zebrafish and human cardiac regeneration is scientifically testable.

Nevertheless, several additional variables must be considered. The corresponding data are presented in Table 22.

**Table 22.** Comparative physiological determinants of regeneration.

| **Determinant** | **Zebrafish** | **Adult human** |
|---|---|---|
| Thermoregulation | Ectothermic | Endothermic |
| Typical temperature | Approximately 28°C in laboratories | Approximately 37°C core temperature |
| Cardiomyocyte proliferative capacity | Retained after injury | Strongly restricted |
| Cardiomyocyte ploidy | Predominantly diploid in commonly studied models | Variable, with substantial polyploidization |
| Metabolic regulation | Species-specific and environmentally responsive | Adapted to sustained mammalian cardiac workload |
| Fibrotic response | Can undergo substantial resolution | Often persistent after major injury |
| Developmental gene reactivation | Supports regeneration | More restricted and context-dependent |

Temperature may affect protein stability, enzymatic kinetics, mitochondrial activity and stress-response signalling.

However, differences in regenerative capacity cannot be attributed to temperature without controlling for developmental state, oxygen availability, cellular ploidy, metabolic demand and evolutionary specialization.

The oxygen-dependent cardiomyocyte cell-cycle arrest hypothesis provides an additional framework for understanding the loss of regenerative capacity during mammalian maturation [7].

The capacity of neonatal mouse hearts to regenerate during a restricted developmental period supports the importance of cellular maturation and regulatory state rather than temperature alone [8].

### 4.12. Proposed evolutionary cardiac restoration framework

Based on the conceptual molecular network and numerical findings, a five-stage restoration framework is proposed.

Figure 16 presents INP-EVO-REGEN-CARDIAC conceptual restoration framework.

**Figure 16.**
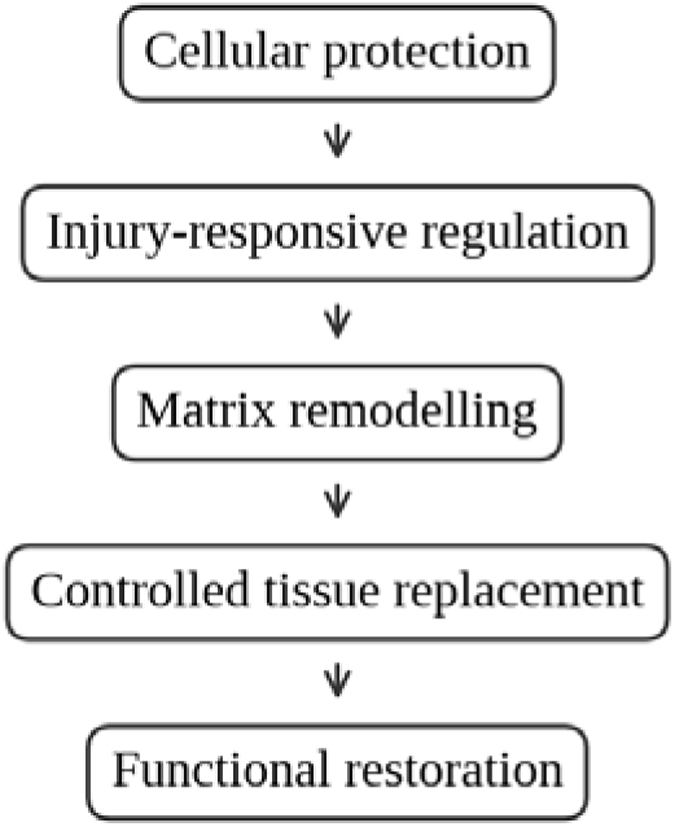
INP-EVO-REGEN-CARDIAC conceptual restoration framework. (Reconstructed from manuscript text or numerical data; original graphic unavailable.)

The proposed framework emphasizes that myocardial regeneration requires more than cellular protection. It additionally requires controlled tissue replacement, matrix restructuring, vascular integration and restoration of electrical and contractile function.

The fisetin–resveratrol combination is currently most relevant as a candidate for investigating the first three stages. Its ability to induce the fourth and fifth stages has not been established.

### 4.13. Clinical translational relevance

The research was partly motivated by a reported personal observation involving improved exercise tolerance, a change in left ventricular ejection fraction from 60% to 65% and disappearance of previously reported mild mitral regurgitation following approximately two months of fisetin and trans-resveratrol supplementation.

This observation is hypothesis-generating only.

Both reported ejection fraction measurements are within the usual normal range, and mild mitral regurgitation may vary with haemodynamic loading conditions and echocardiographic technique.

Furthermore, the absence of documented mitral regurgitation on a subsequent examination does not establish structural valve regeneration or myocardial tissue replacement.

No clinical efficacy inference was incorporated into the mathematical model.

The reported high-dose continuous fisetin regimen also cannot be considered established as safe or effective based on this observation. Pharmacokinetic, toxicological and medication-interaction studies remain necessary.

### 4.14. Study limitations

The present investigation has several substantial limitations.

The corresponding data are presented in Table 23.

**Table 23.** Limitations and required corrective research.

| **Limitation** | **Required next investigation** |
|---|---|
| Genome assemblies not fully acquired | Verified sequence acquisition and indexing |
| No actual orthologue alignment | Comparative sequence and gene-tree analysis |
| No measured transcriptomic inputs | Human and zebrafish RNA-seq integration |
| Identical gene-expression priors | Experimentally estimated gene-specific effects |
| Hypothetical dynamical coefficients | Calibration against myocardial injury datasets |
| Simplified five-state model | Cell-type-specific molecular network modelling |
| No compound pharmacokinetics | Exposure and metabolite modelling |
| No explicit pharmacological interaction term | Concentration-response combination studies |
| No temperature-dependent coefficients | Controlled temperature and oxygen experiments |
| No solver convergence study | Numerical stability and convergence validation |
| No experimental regeneration measurements | Lineage tracing and functional cardiac assays |
| Limited INP execution | Complete computational and comparative genomic validation |

These limitations prevent the study from establishing therapeutic efficacy, validated pharmacological synergy or a newly discovered regenerative mechanism.

The principal contribution is the formulation of a reproducible exploratory computational framework and a set of experimentally testable hypotheses.

## 5. Proposed experimental validation and computational expansion

### 5.1. Comparative transcriptomic analysis

The next phase should acquire processed and raw gene-expression datasets representing zebrafish cardiac regeneration, neonatal mammalian regeneration and adult human myocardial injury.

The proposed workflow is:

Figure 17 presents proposed comparative transcriptomic and pharmacological signature analysis pipeline.

**Figure 17.**
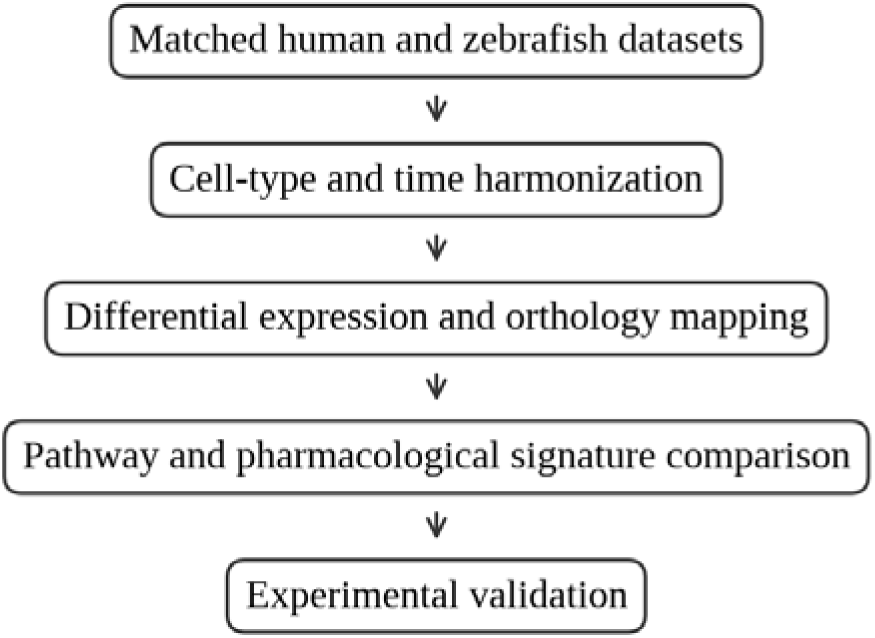
Proposed comparative transcriptomic and pharmacological signature analysis pipeline. (Reconstructed from manuscript text or numerical data; original graphic unavailable.)

Candidate algorithms include DESeq2 or edgeR for sample-level differential expression, appropriate single-cell analysis tools for cell-type identification, gene-set enrichment analysis and orthology-aware pathway comparison.

For single-cell studies, biological samples rather than individual cells should serve as the primary independent units of statistical inference.

### 5.2. Experimental combination-response design

Human induced pluripotent stem-cell-derived cardiomyocytes and human mitral valvular interstitial cells should be investigated separately because myocardial regeneration and valvular remodelling are biologically distinct processes.

The corresponding data are presented in Table 24.

**Table 24.** Proposed experimental groups.

| **Group** | **Experimental condition** |
|---|---|
| A | Uninjured vehicle control |
| B | Injured vehicle control |
| C | Injury + fisetin |
| D | Injury + trans-resveratrol |
| E | Injury + combination |
| F | Appropriate positive control |

Multiple compound concentrations and combination ratios should be evaluated after preliminary cytotoxicity and exposure assessment.

The reported oral intake ratio may serve as a hypothesis for laboratory ratio selection, but it should not be assumed to represent cardiac tissue exposure.

### 5.3. Gene-expression interaction analysis

For each gene, an experimentally fitted factorial model could be constructed:

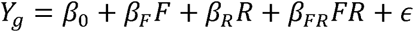

Where:

- *Y_g_* represents normalized expression.
- *β_F_* represents the individual fisetin effect.
- *β_R_* represents the individual resveratrol effect.
- *β_FR_* represents the estimated interaction.
- *ϵ* represents residual variation.

The interaction coefficient would be estimated from experimental observations rather than assigned hypothetical distributions.

Multiple-testing correction would be applied when evaluating transcriptome-wide interactions.

### 5.4. Molecular and functional validation panel

The corresponding data are presented in Table 25.

**Table 25.** Proposed molecular biomarkers and experimental endpoints.

| **Biological process** | **Molecular targets** | **Experimental assessment** |
|---|---|---|
| Lysosomal regulation | ATP6AP2, LAMP1, SQSTM1 | Lysosomal pH and autophagic flux |
| Injury-responsive transcription | IFRD1 | RT-qPCR and protein expression |
| Stress resistance | FOXO3, SOD2, CAT | Nuclear localization and ROS assays |
| Metabolic regulation | SIRT1, AMPK, PPARGC1A | ATP and mitochondrial respiration |
| Inflammation | NFKB1, NLRP3, IL1B, IL6 | Cytokine and pathway activity assays |
| Senescence | CDKN2A, CDKN1A | SA-β-gal and senescence markers |
| Fibrosis | TGFB1, SMAD3, COL1A1, ACTA2 | Collagen and matrix measurements |
| Proliferation | MKI67, AURKB | Cell-cycle and cytokinesis assays |
| Genomic integrity | TP53, ATM, γH2AX | DNA damage and genomic safety |
| Contractile function | ACTC1, ACTN2 | Contractility and sarcomere organization |
| Electrical integration | GJA1 | Electrophysiology |
| Vascular support | VEGFA, KDR | Endothelial response assays |

Cardiomyocyte DNA synthesis should not be interpreted as proof of completed cell division. Evidence of cytokinesis and newly generated functional cardiomyocytes would be required.

### 5.5. Future temperature-dependent investigations

Temperature and oxygen-associated effects should be evaluated independently using controlled laboratory models.

The primary objective would be to determine whether environmental and metabolic conditions alter regenerative gene regulation without causing cellular stress, loss of viability or abnormal proliferation.

The experimental findings could subsequently support a temperature-dependent extension of the myocardial differential equation model.

No human temperature manipulation is proposed.

### 5.6. Independent scientific validation criteria

Before the research can support a therapeutic development programme, the following evidence would be required: (Supplementary Table S1).

## 6. Conclusion

The present study establishes an exploratory computational systems biology framework for investigating evolutionary cardiac regeneration and the potential complementary molecular activities of fisetin and trans-resveratrol.

Historical comparative genomic evidence demonstrates substantial orthologous conservation between zebrafish and humans, providing a foundation for investigating conserved but differentially regulated myocardial repair pathways.

ATP6AP2, IFRD1 and FOXO3 were selected as candidate regulators representing lysosomal homeostasis, injury-responsive transcription and cellular stress adaptation.

Monte Carlo gene-expression simulations demonstrated the mathematical consequences of positive, neutral and negative interaction assumptions. However, they did not establish compound-specific activation of these genes.

The nonlinear myocardial injury model identified potentially important interactions among oxidative stress, inflammation, fibrosis, tissue viability and repair-associated activity.

Combined fisetin–resveratrol intervention produced a 74.94% reduction in the simulated fibrosis index and an approximately 85.3% reduction in the simulated inflammation index relative to the untreated model.

Nevertheless, the combination did not demonstrate net myocardial regeneration and did not outperform resveratrol alone in preserving the viable tissue index.

The fish-like benchmark demonstrated substantially greater restoration because of its assigned regenerative capacity, emphasizing the mathematical distinction between protective intervention and intrinsic tissue regeneration.

The proposed evolutionary cardiac restoration framework integrates cellular protection, injury-responsive regulation, extracellular matrix remodelling, controlled proliferation and functional tissue restoration.

Future research must establish whether these stages can be modulated through experimentally validated molecular interventions without compromising genomic integrity or physiological function.

The central hypothesis arising from this investigation is that limited human cardiac regeneration may involve differential regulation of conserved evolutionary molecular networks, and that pharmacological modulation of selected components may contribute to cardiac protection or repair.

Whether fisetin and trans-resveratrol can reproduce a genuine zebrafish-like regenerative programme in adult human myocardium remains an open scientific question.

## Supporting information

python

## 7. Declarations

### Study classification

Exploratory computational modelling and hypothesis-generating research.

### Ethical approval

No new human or animal experiments were conducted as part of the numerical study. Institutional requirements should be confirmed before manuscript submission.

### Author contributions

To be finalized according to actual research contributions.

### Data availability

The original numerical simulation scripts and structured result files constitute the computational data supporting this manuscript.

### Code availability

The external simulation algorithms were implemented in Python. The original INP 8.2.1 master was not modified by these scripts.

### Clinical applicability

No clinical treatment recommendation, validated therapeutic dose or demonstrated myocardial regeneration claim is made.

### Artificial intelligence disclosure

AI-assisted research synthesis, computational model development and manuscript preparation were used. The authors should independently verify all scientific content, numerical methods and references before publication.

## 8. Supplementary computational materials

**Supplementary S1 — Gene-expression simulation**

Monte Carlo algorithm · ATP6AP2, IFRD1 and FOXO3Python source code□ (Supplementary Figure S1).

**Supplementary S2 — Gene-expression results**

Expression distributions and interaction statisticsNumerical results□

**Supplementary S3 — Myocardial dynamical model**

Five coupled differential equations · 50,000 trajectoriesPython source code□

**Supplementary S4 — Myocardial simulation results**

Temporal trajectories and sensitivity intervalsComplete numerical results□

---

Additional genomic and research resources (Supplementary Table S2).

**Supplementary Table S1.** Validation criteria.

| **Validation domain** | **Required evidence** |
|---|---|
| Molecular activity | Reproducible compound-specific target modulation |
| Pharmacological synergy | Statistically supported interaction across concentrations |
| Evolutionary conservation | Verified orthology and regulatory similarity |
| Cardiac protection | Reduced injury with preserved cellular function |
| Genuine regeneration | Demonstrated cardiomyocyte replacement |
| Functional restoration | Improved contractility and electrical integration |
| Safety | Absence of unacceptable cytotoxicity or abnormal proliferation |
| Reproducibility | Independent experimental replication |

**Supplementary Table S2.** Research resources.

| **Resource** | **Access** |
|---|---|
| Zebrafish GRCz12tu genome | NCBI genome repository |
| Human GRCh38.p14 | NCBI assembly GCF_000001405.40 |
| Zebrafish regeneration atlas | Research article DOI |
| Processed regeneration datasets | Zenodo 14991776 |
| Zebrafish Information Network | ZFIN |
| Comparative genomics | Ensembl |
| Protein knowledgebase | UniProt |

**Supplementary Figure S1.**
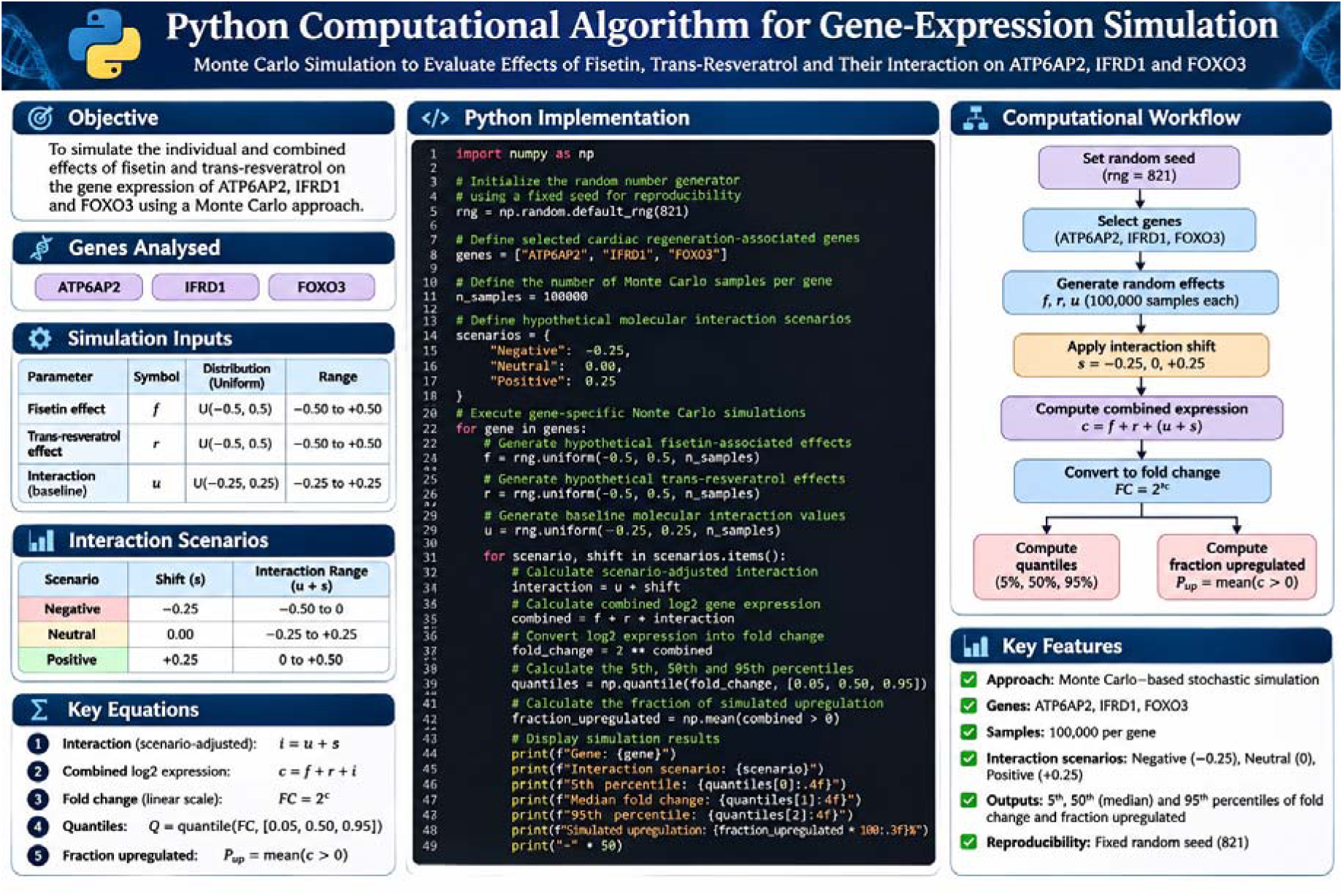
Python algorithm infographic (original supplied image). The editable code in Section 2.6.3 is authoritative; the infographic may contain rendering errors.

