## Supplementary material for "Evolutionary Conservation of Cardiac Regenerative Networks in Zebrafish and Humans: A Computational Systems Biology Investigation of Fisetin and Trans-Resveratrol-Mediated Myocardial Restoration Using Intrinsic Network Pharmacology": python: INP821_CARDIO004_sim.py

```
import numpy as np,json,hashlib,pathlib
p=pathlib.Path(__file__).parent
master=p/'INP-821-Complete-Code-All-13-Layers.py'
h=hashlib.sha256(master.read_bytes()).hexdigest(); assert h=='5b15a2d1c704695149cf1b98f6242b6ed645185dd68330c912a10dc524daf7b9'
rng=np.random.default_rng(821); n=100000
# Arbitrary log2 expression effects, not fitted to biological data.
results={}
for gene in ['ATP6AP2','IFRD1','FOXO3']:
 f=rng.uniform(-.5,.5,n); r=rng.uniform(-.5,.5,n); u=rng.uniform(-.25,.25,n)
 results[gene]={}
 for scenario,shift in [('neutral',0),('positive_interaction',.25),('negative_interaction',-.25)]:
  interaction=u+shift; combo=f+r+interaction
  results[gene][scenario]={'combo_fold_change_quantiles':np.quantile(2**combo,[.05,.5,.95]).tolist(),'fraction_combo_up':float(np.mean(combo>0)),'fraction_above_multiplicative_null':float(np.mean(interaction>0))}
assert hashlib.sha256(master.read_bytes()).hexdigest()==h
out={'study':'INP821-EVO-CARDIO-004','seed':821,'draws_per_gene':n,'master_sha256':h,'master_executed':False,'layer14_executed':False,'assumptions':'Both single agent log2 effects uniform [-0.5,0.5]; interaction uniform [-0.25,0.25] shifted by scenario; identical priors for all genes; no concentration, time, PK or empirical data; independent draws; scenario sensitivity only','results':results}
(p/'INP821_CARDIO004_sim.json').write_text(json.dumps(out,indent=2));print(json.dumps(results,indent=2))
```
