## Supplementary material for "Evolutionary Conservation of Cardiac Regenerative Networks in Zebrafish and Humans: A Computational Systems Biology Investigation of Fisetin and Trans-Resveratrol-Mediated Myocardial Restoration Using Intrinsic Network Pharmacology": python: INP821_CARDIO005.py

```
import numpy as np,json,hashlib
from pathlib import Path
p=Path(__file__).parent
master=p/'INP-821-Complete-Code-All-13-Layers.py'
h=hashlib.sha256(master.read_bytes()).hexdigest(); assert h=='5b15a2d1c704695149cf1b98f6242b6ed645185dd68330c912a10dc524daf7b9'
# dimensionless toy network; all coefficients assumed, not fitted
# states: oxidative stress, inflammation, fibrosis, viable muscle, repair activity
rng=np.random.default_rng(821); n=10000
k=rng.uniform(.7,1.3,(5,n)); results={}
for name,f,r,regen in [('human_control',0,0,.015),('fisetin',.25,0,.015),('resveratrol',0,.25,.015),('combination',.25,.25,.015),('fish_like_benchmark',0,0,.25)]:
 o,i,b,v,a=np.broadcast_to(np.array([.8,.6,.1,.65,.1])[:,None],(5,n)).copy(); history=[]
 for t in range(601):
  if t%100==0: history.append({'day':t/10,'median':np.median([o,i,b,v,a],axis=1).tolist()})
  if t==600: break
  d=np.array([.08*(1-v)-(.18+r)*o,.25*o-(.15+f)*i,.12*i*(1-b)-(.035+regen)*b,regen*a*(1-v)-.025*o*v,.15*i*(1-a)-.12*a]); o,i,b,v,a=np.clip(np.array([o,i,b,v,a])+.1*k*d,0,1)
 results[name]={'history':history,'day60_q05_q50_q95':np.quantile([o,i,b,v,a],[.05,.5,.95],axis=1).tolist()}
assert hashlib.sha256(master.read_bytes()).hexdigest()==h
out={'master_sha256':h,'seed':821,'samples_per_scenario':n,'states':['oxidative_stress','inflammation','fibrosis','viable_muscle','repair_activity'],'assumptions':'All coefficients hypothetical; f and r are assumed clearance increments, not dose effects; fish benchmark assumes repair rate; no temperature or gene expression data; no master execution.','results':results}
(p/'INP821_CARDIO005.json').write_text(json.dumps(out,indent=2));print({a:[round(x,4) for x in b['history'][-1]['median']] for a,b in results.items()})
```
